# Deep grey matter atrophy across neurodegenerative disorders: a normative modelling study

**DOI:** 10.64898/2026.12.09.772585

**Authors:** Arit Banerjee, Fan Yang, Fanny Munsch, West Williams, Siddharth Balakrishnan, Joyita Dutta, Taylor Young, Christopher C. Hemond, Aurélie Ruet, Thomas Tourdias, Alberto Cacciola, Manojkumar Saranathan, the Alzheimer’s Disease Neuroimaging Initiative (ADNI)

## Abstract

Alzheimer’s disease, Frontotemporal dementia, Multiple Sclerosis and Parkinson’s disease have distinct patterns of neuronal loss, but all four affect deep grey matter structures. Most studies have examined these diseases separately, so it remains unclear whether they share patterns of deep grey matter involvement or affect these regions differently. Deep grey matter structures were segmented using a multi-atlas pipeline in 3,351 participants (aged 19 to 100 years) from seven cohorts, spanning mild cognitive impairment and Alzheimer’s disease, three variants of frontotemporal dementia, clinically isolated syndrome and two forms of multiple sclerosis and two stages of Parkinson’s disease, alongside healthy controls.

Normative modelling was applied to volumetric and shape measurements of twenty-one bilateral deep grey matter nuclei to reveal shared and disease-specific involvement. Age, sex, intracranial volume and site-adjusted normative models were built from 2,619 healthy controls, providing deviation scores for volume and six shape features. Group-level deviations, extreme individual deviation counts, divergence age, shape-volume divergence concordance, hemispheric laterality and neuropsychological associations were compared across disease subgroups, and cross-disease similarities were assessed using hierarchical clustering.

Normative modelling identified more abnormal regions than case-control comparisons in early disease. Deep grey matter was abnormal in all four diseases, with a shared set of nuclei (hippocampus, claustrum, mediodorsal nucleus and pulvinar) affected across Alzheimer’s disease, Frontotemporal dementia and Multiple Sclerosis to differing extents. The wider pattern differed by network. Limbic nuclei (hippocampus, amygdala and accumbens) and the claustrum were most affected in Alzheimer’s disease and Frontotemporal dementia, whereas in Multiple sclerosis the thalamic and sensory relay nuclei (pulvinar and lateral geniculate) predominated, sparing limbic and basal nuclei. Parkinson’s disease showed the smallest abnormalities, with relative hypertrophy in some nuclei and focal changes in the lateral geniculate nucleus, amygdala and caudate.

Divergence occurred earliest in the hippocampus and amygdala in Alzheimer’s disease (57.0 and 57.4 years) and the claustrum and mediodorsal nucleus in behavioural variant frontotemporal dementia (46.0 and 46.1 years). Shape features identified abnormalities not detected by volume alone in the lateral geniculate nucleus in early mild cognitive impairment, the amygdala in prodromal Parkinson’s disease and the ventral lateral anterior nucleus in relapsing-remitting multiple sclerosis. Deep grey matter involvement was shared across diseases, with thalamic nuclei forming one component of a disease-specific pattern. Volume captured most of the changes, while shape revealed a few additional abnormalities. Normative modelling also showed differences between individual patients that were less apparent in group-level analyses.

## Introduction

Deep grey matter (DGM) structures comprising the thalamic and basal nuclei, and limbic subcortical structures like amygdala and hippocampus are densely connected with the cortex^1^ and with each other. Alterations to DGM nuclei in neurodegenerative diseases like Alzheimer’s disease (AD), Frontotemporal dementia (FTD), Multiple Sclerosis (MS), and Parkinson’s disease (PD) may therefore reflect or contribute to cortical pathology, white matter damage and disrupted cortico-subcortical circuits.^2–8^ The role of DGM structures in these diseases is increasingly recognised, and their involvement has been linked to cognitive and clinical decline.^2–5^

Among these deep grey structures, the thalamus serves as a relay centre for primary sensory input to the cortex and facilitates movement, arousal, executive function, learning, memory, and multisensory integration through dense, reciprocal connections with the cortex and other subcortical structures,^9,10^ and it has been implicated across the full spectrum of AD, FTD, MS and PD.^1–3,5,6,9,10^ The basal nuclei and limbic structures share circuits with the thalamus and cortex and are prominent sites of disease in all of these conditions.^11,12^ Despite their distinct clinical definitions these conditions overlap, for example AD can present with aphasia, apraxia and agnosia and, in its language-led form resembles the primary progressive aphasia variants of FTD.^13^ It also has behavioral/executive deficits that resemble behavioral subtype of FTD.^13,14^ Thus it remains unclear whether DGM involvement reflects a common mechanism across these diseases, or whether it arises independently in each disease, through unrelated mechanisms.

In AD, atrophy develops slowly over three to four decades,^15^ and volume loss appears first in the hippocampus and amygdala and then the temporal cortex, and later the thalamus and striatum, including the nucleus accumbens.^15,16^ The anterior thalamic nuclei which is part of the Papez circuit are among the earliest thalamic nuclei affected,^16^ and post-mortem work confirms selective involvement of limbic thalamic nuclei.^17^ In FTD, subcortical atrophy may begin 8 to 10 years earlier than expected,^18^ and it has been seen that the mediodorsal nucleus is affected in all subtypes,^19,20^ and the basal nuclei are also affected.^3^ Nuclear level segmentation separates behavioural variant FTD from AD,^21^ and these subcortical patterns across FTD syndromes are both shared and disease specific.^22^ In MS, the thalamus is among the earliest grey matter structures affected,^8,23^ through direct damage next to the third ventricle in progressive disease^24^ and indirect loss of input from white matter lesions and the spinal cord.^25,26^ Thalamic atrophy affects sensorimotor and cognitive function^27^ which is seen to persist throughout the disease, especially in the medial and posterior nuclei^6^ and tracks cognitive impairment, while thalamic and basal nuclei atrophy independently predict slowed information processing.^28,29^ In PD, atrophy is seen in the putamen and amygdala,^30^ the intralaminar thalamic nuclei show selective neuronal loss,^31^ and basal nuclei connectivity is disrupted by dopaminergic loss.^4^

DGM involvement appears in all these diseases, but the nuclei affected differ.^21^ Their dense connections with the cortex make these structures likely hubs for damage that starts elsewhere.^3,16,17^ What is not clear is whether the same nuclei in the thalamus and basal nuclei are affected in the same way in every disease or differently in each. Studying these diseases together rather than in isolation, shows what they share and what sets each apart, which can improve both our understanding and diagnosis.

Several methodological challenges have prevented the question of whether the same DGM nuclei are affected in the same way across these diseases from being fully addressed until recently. Specifically, reliable segmentation of thalamic nuclei has been a major obstacle as these nuclei show little contrast on routine T1-weighted MRI. Most studies have therefore treated structures such as the thalamus as a single entity. Yet several nuclei, including the mediodorsal and pulvinar are affected in disease,^32^ which whole-structure measures conceal. Accurate segmentation of the DGM reliably from standard T1-weighted MRI remains difficult. FreeSurfer and FMRIB Software Library (FSL) are widely used and each has clear strengths and weaknesses.^33,34^ FreeSurfer segments the thalamic nuclei, but its basal nuclei segmentation is less accurate than that of FSL FIRST (FMRIB’s Integrated Registration and Segmentation Tool),^33^ the latter of which does not segment the thalamic nuclei.^35^ However, neither tool covers the full set of structures needed here, and neither segments the claustrum. A recent method called subcortical-THalamus Optimized Multi-Atlas Segmentation (sTHOMAS) has been proposed that segments thalamic and basal nuclei together with a wider set of DGM structures, including the claustrum, in a single pipeline.^1,36,37^ It has been validated using manual segmentation and performed favourably against both FreeSurfer and FSL.^38,39^

While some studies have examined the role of subcortical structures like basal or thalamic nuclei in neurodegenerative diseases, few comparative studies especially at the level of DGM nuclei have been proposed.^40–44^ A recent study from Mäki-Marttunen et al.^45^ comparing thalamic nuclei volumes across multiple psychiatric and neurodegenerative conditions, using FreeSurfer based segmentation is the most comprehensive single method comparison. Work on the hippocampus suggests that shape can change independently of volume, and sometimes before volume loss can be detected,^46^ and shape analyses of larger subcortical structures have described regionally specific changes: in the striatum in FTD and AD,^47^ in the caudate, putamen and thalamus in AD,^48,49^ in the pallidum and striatum in MS,^50^ and in the putamen, caudate and amygdala from early stages of PD.^51^ However, to our knowledge, shape has not been examined at the level of individual DGM nuclei across diseases.

Most published studies have used case-control designs contrasting group means using ANOVA or analysis of covariance (ANCOVA)^19–21^. Normative modelling (NM) is increasingly being proposed as a better alternative as it evaluates atrophy at an individual level, enabling characterization of disease heterogeneity, that is often missed in case-control studies.^9,52–58^. In NM, z-scores are generated for each individual using a reference model built from a large cohort of healthy controls, adjusting for age, sex, intracranial volume (ICV) and site^53–58^.

Here, we present the first normative models of volume and shape in DGM nuclei to characterise atrophy across multiple neurodegenerative diseases in a unified analysis framework^1,36,37^. Specifically, NM was applied to volume and shape features of twenty-one bilateral DGM structures, twenty of which (thalamic nuclei, basal nuclei, red nucleus, amygdala and claustrum) were obtained from sTHOMAS and the hippocampus from FreeSurfer in 3,351 individuals. Volume atrophy was characterised across diseases to identify shared and disease-specific patterns while shape features were examined to characterize changes that were not captured by volume alone. The age at which each structure diverged from normative trajectories was estimated from cross-sectional data to examine temporal patterns. Finally, deviations were correlated to neuropsychological performance.

## Materials and methods

### Participants and datasets

A total of 3,351 participants from seven neuroimaging cohorts were included, of whom 2,619 were healthy controls and 732 were patients. The Alzheimer’s Disease Neuroimaging Initiative (ADNI; n = 380) cohort was composed of 108 controls (49% female), 110 with early mild cognitive impairment (EMCI; 45%), 90 with late mild cognitive impairment (LMCI; 53%) and 72 with AD (40%). The National Institute of Neurological Disorders and Stroke Frontotemporal Dementia cohort (NIFD; n = 274) comprised 136 controls (57%), 65 with behavioural variant frontotemporal dementia (bvFTD; 28%), 36 with progressive non-fluent aphasia (PNFA; 53%) and 37 with semantic variant frontotemporal dementia (svFTD; 41%). The Parkinson’s Progression Markers Initiative (PPMI; n = 321) comprised 81 controls (36%), 69 with prodromal PD (49%) and 171 with baseline PD (37%). The Bordeaux cohort (n = 180) comprised 98 controls (70%), 29 with clinically isolated syndrome (CIS; 72%) from MICROSEP, 30 with relapsing-remitting multiple sclerosis (RRMS; 63%) from AUBACOG and 23 with primary progressive multiple sclerosis (PPMS; 70%) from PROCOG. Further controls came from OASIS-3 (n = 450; 61%), HCP-Aging (n = 715; 56%) and HCP-YA (n = 1,031; 57%). Ages ranged from 19 to 100 years. In addition, data from the National Alzheimer’s Coordinating Center (NACC; n = 398) were used as an external validation cohort: 198 controls (63 M, 135 F), 100 with MCI (45 M, 55 F) and 100 with AD (49 M, 51 F).

### MRI data

Three-dimensional T1-weighted structural MRI scans were used from all seven cohorts. ADNI images had been acquired on 3-T Siemens scanners, predominantly at 1.0 × 1.0 × 1.2 mm^3^ voxel resolution. NIFD images had been predominantly acquired at approximately 1-mm isotropic resolution, with some variation across scans. PD images had been acquired across multiple sites with varying acquisition protocols, predominantly at 1-mm isotropic resolution. MS images from the Bordeaux cohort were acquired on a 3-T scanner using a T1-weighted MPRAGE sequence at 1-mm isotropic resolution. HCP-YA and HCP-Aging images had been acquired at 3T with isotropic resolutions of 0.7 mm and 0.8 mm, respectively. Acquisition parameters varied across datasets and imaging sites.

### Deep grey matter nuclei segmentation

Automated segmentation of DGM structures was performed using sTHOMAS (subcortical Thalamus Optimised Multi-Atlas Segmentation)^1^ which extends the original THOMAS thalamic segmentation framework^36^ by incorporating HIPS (Histogram-based polynomial synthesis) white-matter-nulled image synthesis,^37^ enhancing intra-thalamic contrast and enabling joint label fusion. The output was twenty bilateral structures grouped into five functional networks: limbic/memory, multimodal/salience, motor/basal ganglia, sensory relay and associative/executive.

Segmentation quality was assessed by visual inspection of the quality-control images generated by the sTHOMAS pipeline. Visual inspection was used to identify potential segmentation and registration errors. The hippocampus was segmented separately with FreeSurfer v7.4.1 and incorporated within the limbic/memory network. In addition, laterality was measured for each region as (L − R) / (L + R). NMs of left volume, right volume and this index were built on the same controls, with age modelled using fractional polynomials and sex, ICV and site included as covariates.^9^ Patients were then compared with controls on their z-scores using unequal-variance z-tests. P-values were corrected across regions within each disease subgroup with the Benjamini–Hochberg method (q < 0.05). ICV was estimated from T1-weighted scans with SynthSeg, a deep learning segmentation tool,^59^ by summing the volumes of the intracranial structures, including cerebrospinal fluid.

### Normative modelling

A multivariable fractional polynomial (MFP) normative model was fitted for each structure, (separated by feature and hemisphere) with the R package mfp,^60,61^ using pooled healthy controls (n = 2,619). For volumes and the three axis lengths (major, minor and least), ICV was included as a fractional polynomial term, since these feature scale with head size. For the three shape ratios (sphericity, elongation and flatness) which do not scale with head size, ICV was not added.

Each participant received an individual normative *z*-score computed as:

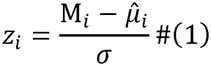

where M*_i_* is the measured value of the structure or shape feature for participant i, *µ̂_i_* is the model-predicted value for participant *i* given their age, sex, ICV, and site, and σ is the residual standard deviation of the control sample. The NM formula is given by:

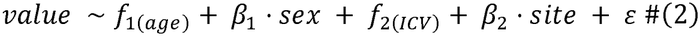

where f(·) is the fractional polynomial transformation of age or ICV selected by the mfp package. Centile curves (5th, 25th, 50th, 75th and 95th) were drawn at the median ICV of the control sample, for females or males and for the site with the most controls. Deviations were called extreme when |z| > 1.96 (2.5th and 97.5th centiles), which is slightly more extreme than the plotted 5th and 95th centiles (|z| = 1.645).

NM Δz maps were also generated for ADNI (EMCI and LMCI pooled, and AD) and, as an external validation, for NACC cohort (MCI and AD), using the same procedures and significance threshold (FDR q < 0.05) as in the main analysis.

### Statistical analysis of group-level volume deviations

Mean differences in z-scores between each disease subgroup and the controls were compared for every structure, using two-sample z-tests with unequal variances. Adjustment for multiple comparisons was done using the Benjamini-Hochberg false discovery rate (FDR) procedure.

To compare the normative approach with a conventional case–control analysis, an ANCOVA (adjusted for age, sex and ICV) was also performed, and Cohen’s d was calculated between each disease subgroup and the controls from its own cohort. For each participant, infranormal (z < −1.96) and supranormal (z > 1.96) volumes were counted across the 21 structures in both hemispheres. The counts were right-skewed, so groups were compared with Kruskal–Wallis tests, followed by Wilcoxon rank-sum tests of each disease subgroup against controls.^9^ Analyses were run in R v4.5.3.

### Normative divergence trajectory analysis

The age at which each structure diverged from normal ageing was also estimated, with the lifespan approach of Planche et al.^8,15,18^ and Coupé et al.^23^ being adapted. Controls were fitted with a polynomial in age (degree chosen by the Bayesian information criterion, BIC) and patients with a smoothed curve. In the approach of Planche et al., each patient trajectory was built from controls at younger ages and patients alone at older ages, whereas here the patient curve was blended into the control curve over 12 years from a subtype-specific starting age, using a cosine weight so that the two joined smoothly. Divergence age was the first age at which the 95% confidence bands stopped overlapping and |Δz| stayed at or above 0.4 SD for at least two consecutive years. The earliest such age was then recorded for each structure, hemisphere and subgroup. Shape was taken to precede volume if it diverged more than 5 years earlier (an arbitrary cut-off), and shape-only abnormalities had no volume divergence. Subtype and Stage Inference (SuStaIn)^62^ was also applied to left-hemisphere z-scores from ADNI as an independent check, comparing controls with early and late MCI and AD (ADNI and the left hemisphere were taken as representative examples). SuStaIn and the divergence order were compared with Kendall tau-b, Spearman ρ and Kendall W.

### Shape feature extraction and selection

Shape features were also extracted from each segmented nucleus with PyRadiomics.^63^ Eight were tested per structure and hemisphere: sphericity, elongation, flatness, least, minor and major axis length, surface area and surface-to-volume ratio. Each was correlated with nucleus volume across subgroups, hemispheres and functional networks. First, the correlation of each shape feature with volume was characterized, and surface area and surface-to-volume ratio were dropped because they were highly correlated with volume (median |r| > 0.85). The volume Δz was then compared with the strongest significant shape Δz in each subgroup and structure, to determine whether shape changed more than volume or independently of it.

### Comparing diseases and associating divergence age to effect size

Δz was correlated across structures between each pair of subgroups (Pearson r) to identify which had similar patterns of abnormality, with non-significant values set to zero. The subgroups were then clustered with the Unweighted Pair Group Method with Arithmetic Mean (UPGMA),^64^ using 1 − Pearson r as the distance. Across all 11 subgroups and 21 structures, the age of volume divergence was recorded, together with whether shape diverged first, volume first, both within five years, or only one measure, and the earliest shape feature. Whether structures that diverged earlier were more abnormal was assessed by regressing mean Δz on divergence age across the significantly diverging left-hemisphere structures in each subgroup (ordinary least squares), and the slope (β), correlation (r) and P value were reported. Finally, principal component analysis (PCA) of the 11 subgroups was performed separately for each hemisphere, on sign-reversed Δz values (including non-significant ones and mean-centered) across the 21 structures and separately for the five networks, with controls (Δz = 0) projected as the reference point.

### Association with neuropsychological scores

Using the normative z-scores described above, bilateral regional and network volumes were correlated with neuropsychological test scores in patients only, separately for each disease. The tests differed between cohorts, so those available in each were used. These were the ADNI composite memory score (ADNI-MEM), the ADNI composite executive function score (ADNI-EF) and the 13-item AD Assessment Scale–Cognitive Subscale (ADAS-Cog 13, reversed so that higher is always better) in AD, the Boston naming test, digit span backward and modified trails in FTD, and the Montreal Cognitive Assessment (MoCA), Symbol Digit Modalities Test (SDMT) and Hopkins Verbal Learning Test–Revised (HVLT-R) in PD.^65–68^ In MS (CIS, RRMS and PPMS combined), the Computerized Speed Cognitive Test (CSCT), California Verbal Learning Test (CVLT) and Brief Visuospatial Memory Test-Revised (BVMT-R) were used. Each test score was regressed on the z-score, age and sex, with education added in AD and FTD and diagnosis (disease stage) in AD and MS, using all patients with that test, and each FTD subtype was analysed on its own. Partial correlations are reported where a positive value means that a larger volume goes with better test performance. P-values were corrected for multiple testing (Benjamini–Hochberg) across the five networks and three tests in each disease or subtype. Individual nuclei were examined only for the tests where the corresponding network atrophy or hypertrophy was significant, with a second correction being performed among those nuclei.

## Results

### Cohort demographics and normative reference

sTHOMAS segmentation and PyRadiomics shape extraction were run on all participants and the outputs were visually checked for quality control. This gave bilateral volumetric and morphological measurements for twenty-one DGM structures organised into five functional networks (**Fig. 1A**; **Table 1**). A total of 3,351 participants spanning eleven disease phenotypes and seven cohorts were included, with age coverage ranging from 19 to 100 years across controls and disease subgroups (**Supplementary Fig. 1**).

**Figure 1.**
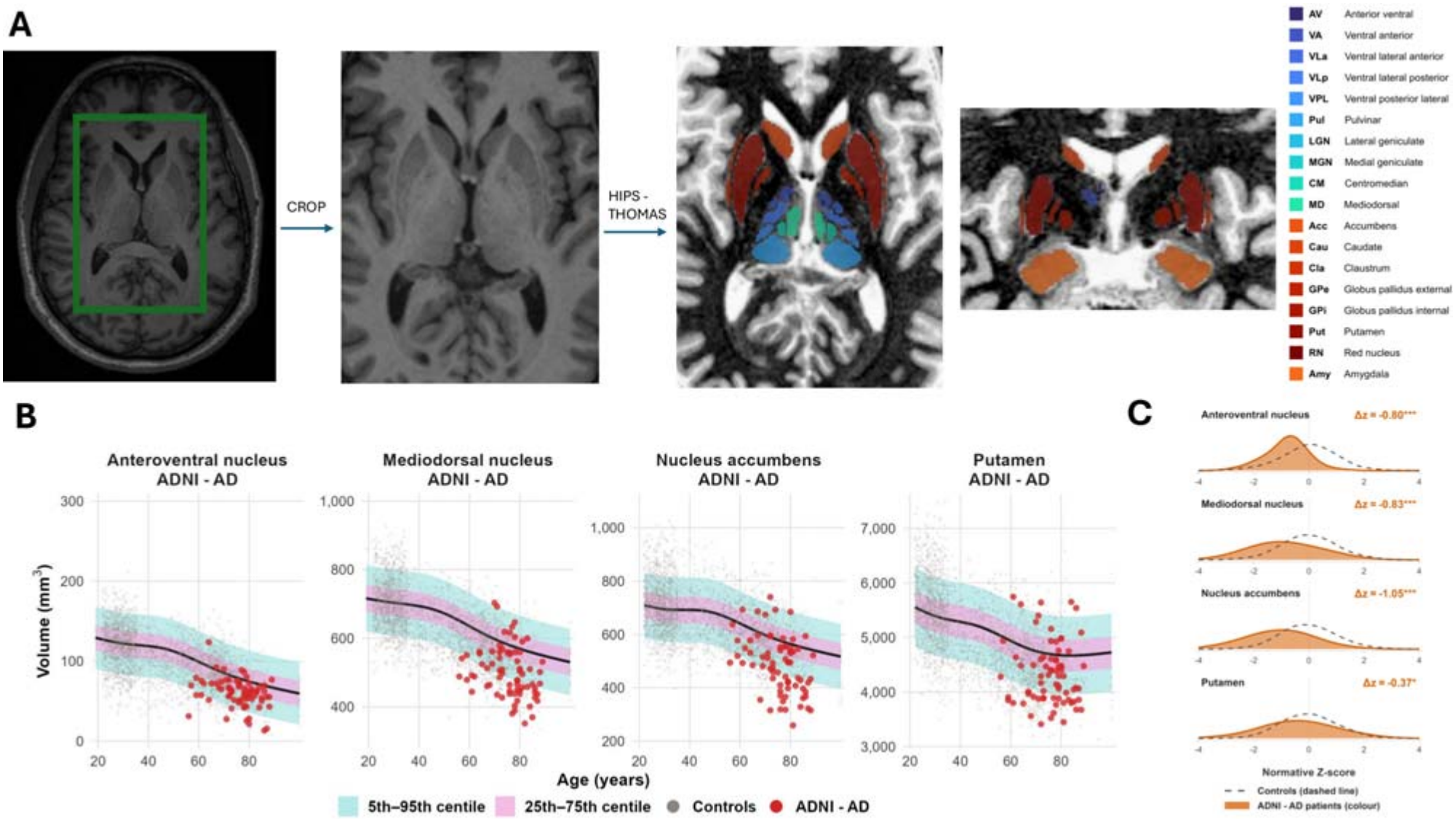
Deep grey matter segmentation and normative modelling. **(A)** Segmentation pipeline. A T1-weighted image is cropped around the deep grey matter (green box) and segmented with HIPS-THOMAS. One axial slice and a coronal slice show the segmentations and the key lists the structures. **(B)** Growth charts of volume against age for four structures in Alzheimer’s disease (ADNI). The black line is the normative median, and the shaded bands show the 25^th^ - 75th and 5^th^ - 95th centiles. Grey points are controls and red points are patients. **(C)** Normative z-score distributions for the same structures. Dashed lines show controls and orange curves show patients. Δz is the mean difference between patients and controls (* q < 0.05, *** q < 0.001).

**Table 1.** Deep grey nuclei: segmentation source and functional network grouping. **Table note**: All structures were segmented bilaterally. WT = whole thalamus (sum of all thalamic nuclei labels). GP = globus pallidus, with GPe and GPi combined. The hippocampus was segmented separately using FreeSurfer v7.4.1; all other structures were derived from sTHOMAS.

| **Abbreviation** | **Full name** | **Structure type** | **Functional network** | **Source** |
|---|---|---|---|---|
| AV | Anteroventral nucleus | Thalamic nucleus | Limbic / Memory | sTHOMAS |
| Acc | Nucleus accumbens | Basal ganglia | Limbic / Memory | sTHOMAS |
| Amy | Amygdala | Subcortical | Limbic / Memory | sTHOMAS |
| WT | Whole thalamus | Thalamus | Multimodal / Salience | sTHOMAS |
| Cla | Claustrum | Subcortical | Multimodal / Salience | sTHOMAS |
| CM | Centromedian nucleus | Thalamic nucleus | Multimodal / Salience | sTHOMAS |
| VA | Ventral anterior nucleus | Thalamic nucleus | Motor / Basal Ganglia | sTHOMAS |
| VLa | Ventral lateral anterior nucleus | Thalamic nucleus | Motor / Basal Ganglia | sTHOMAS |
| VLp | Ventral lateral posterior nucleus | Thalamic nucleus | Motor / Basal Ganglia | sTHOMAS |
| GP | Globus pallidus (GPe + GPi) | Basal ganglia | Motor / Basal Ganglia | sTHOMAS |
| GPe | Globus pallidus externus (external segment) | Basal ganglia | Motor / Basal Ganglia | sTHOMAS |
| GPi | Globus pallidus internus (internal segment) | Basal ganglia | Motor / Basal Ganglia | sTHOMAS |
| Put | Putamen | Basal ganglia | Motor / Basal Ganglia | sTHOMAS |
| RN | Red nucleus | Subcortical | Motor / Basal Ganglia | sTHOMAS |
| VPL | Ventral posterior lateral nucleus | Thalamic nucleus | Sensory relays | sTHOMAS |
| LGN | Lateral geniculate nucleus | Thalamic nucleus | Sensory relays | sTHOMAS |
| MGN | Medial geniculate nucleus | Thalamic nucleus | Sensory relays | sTHOMAS |
| MD | Mediodorsal nucleus | Thalamic nucleus | Associative / Executive | sTHOMAS |
| Pul | Pulvinar | Thalamic nucleus | Associative / Executive | sTHOMAS |
| Cau | Caudate | Basal ganglia | Associative / Executive | sTHOMAS |
| Hippo | Hippocampus | Medial temporal lobe | Limbic / Memory | FreeSurfer v7.4.1 |

### Normative modelling detects more structural abnormalities

Growth charts and ridge plots of individual normative *z*-score distributions were generated for four structures (the anteroventral nucleus, mediodorsal nucleus, nucleus accumbens and putamen) in AD from ADNI, with Δ*z* indicating the mean case–control difference as a representative example. (**Fig. 1B and 1C**). AD and these nuclei were chosen because volume loss in these structures has been reported in earlier studies.^9,15,21^ Growth charts in AD for all structures in both hemispheres are shown in **Supplementary Fig. 2**. Most patients had volumes predominantly below the normative model median in the anteroventral nucleus, mediodorsal nucleus and nucleus accumbens on the growth charts, often close to or beyond the lower centile band. The putamen overlapped the normative range more. The ridge plots on the other hand show the patient distributions shifted to the left of the controls. Mean deviations were largest in the nucleus accumbens (Δz = −1.05), followed by the mediodorsal nucleus (Δz = −0.83) and anteroventral nucleus (Δz = −0.80), all *P* < 0.001, and smallest in the putamen (Δz = −0.37, *P* < 0.05).

NM found more significant regional abnormalities than a conventional case–control comparison (ANCOVA, with effect sizes expressed as Cohen’s d) in both early mild cognitive impairment and prodromal PD (**Fig. 2A**). In early mild cognitive impairment, Cohen’s d found atrophy of the nucleus accumbens and amygdala, and the NM also found atrophy of the putamen and pulvinar. In prodromal PD, Cohen’s d was significant only in the lateral geniculate nucleus and left amygdala, while the NM also found the right caudate and left ventral posterolateral nucleus. Normative z-scores were calculated for each participant, so extreme deviations were also counted per person (**Fig. 2B**). Infranormal deviations (*z* < −1.96) differed across groups (Kruskal–Wallis *P* < 2.2 × 10□¹□) and were most frequent in bvFTD. Supranormal deviations (*z* > 1.96) were fewer but also differed (*P* = 2.5 × 10□ □).

**Figure 2.**
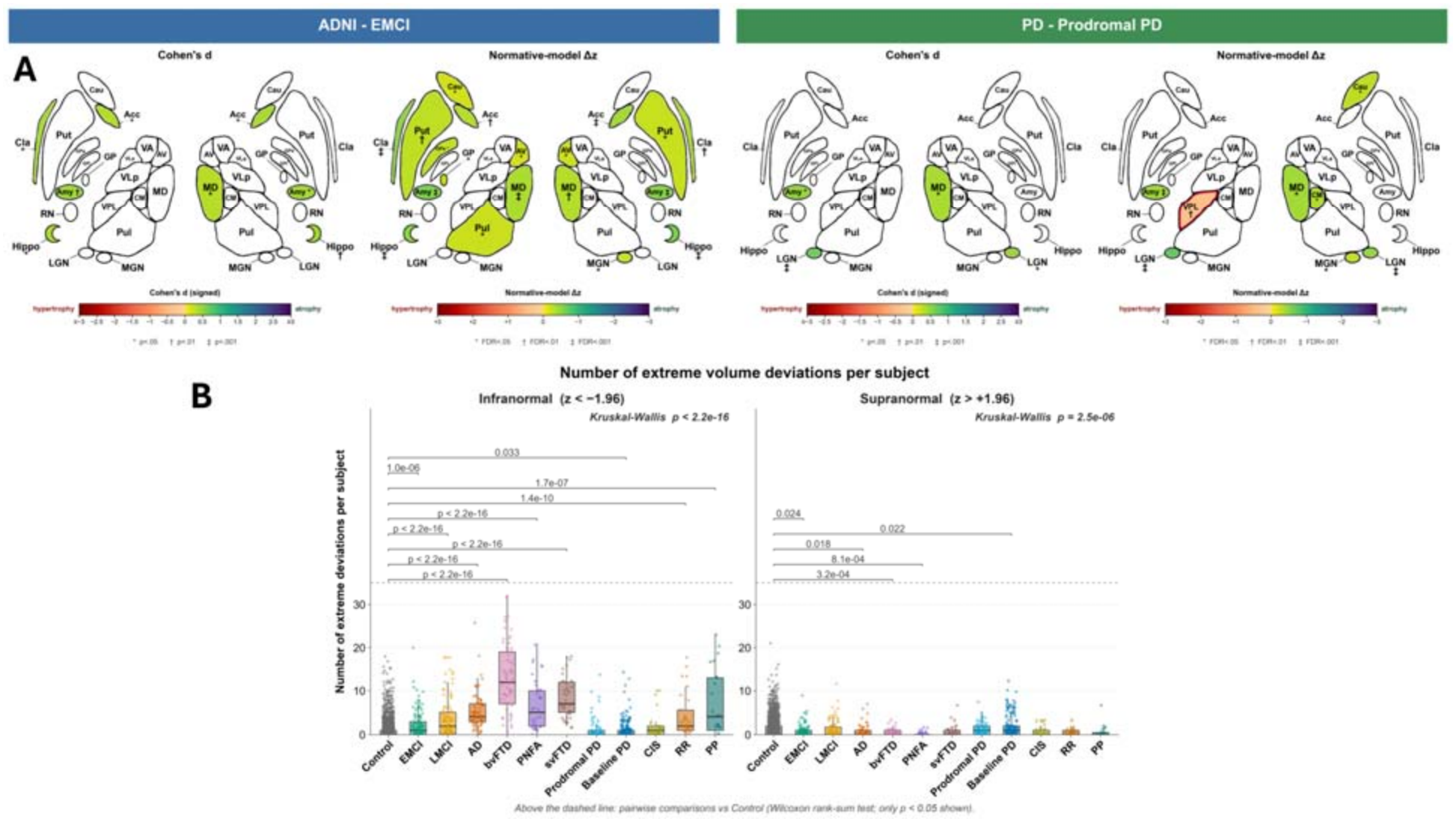
Normative modelling finds more affected nuclei than case-control comparison. **(A)** Cohen’s d (left) and normative model Δz (right) maps for early mild cognitive impairment (ADNI) and prodromal Parkinson’s disease, with both hemispheres shown. The normative model maps show additional affected nuclei. Asterisks mark significance (Cohen’s d: * p < 0.05, † p < 0.01, ‡ p < 0.001. Δz: * FDR < 0.05, † FDR < 0.01, ‡ FDR < 0.001). **(B)** Number of extreme volume deviations per participant, below (infranormal, z < −1.96, left) and above (supranormal, z > 1.96, right) the normative range, counted across 21 structures in both hemispheres. Dots are participants, and boxes show the median and interquartile range. Kruskal–Wallis tests compared all groups. Brackets mark Wilcoxon rank-sum comparisons with controls (only p < 0.05 shown).

### Deep grey matter volume deviations are disease-specific

Δz differed across structures and disease subgroups, with each disease showing a distinct anatomical pattern (left hemisphere, **Fig. 3A**). FTD showed the largest deviations, in svFTD (hippocampus −3.45, amygdala −3.22, nucleus accumbens −2.85) and in bvFTD (claustrum −2.82, mediodorsal nucleus −2.44), all q < 0.05. AD was affected widely too especially in the hippocampus, amygdala and claustrum. In PPMS, the mediodorsal nucleus, lateral geniculate nucleus and pulvinar were most affected. PD changes were smaller and mixed with baseline patients showing a hypertrophied pallidum but atrophied lateral geniculate nucleus, amygdala and caudate.

**Figure 3.**
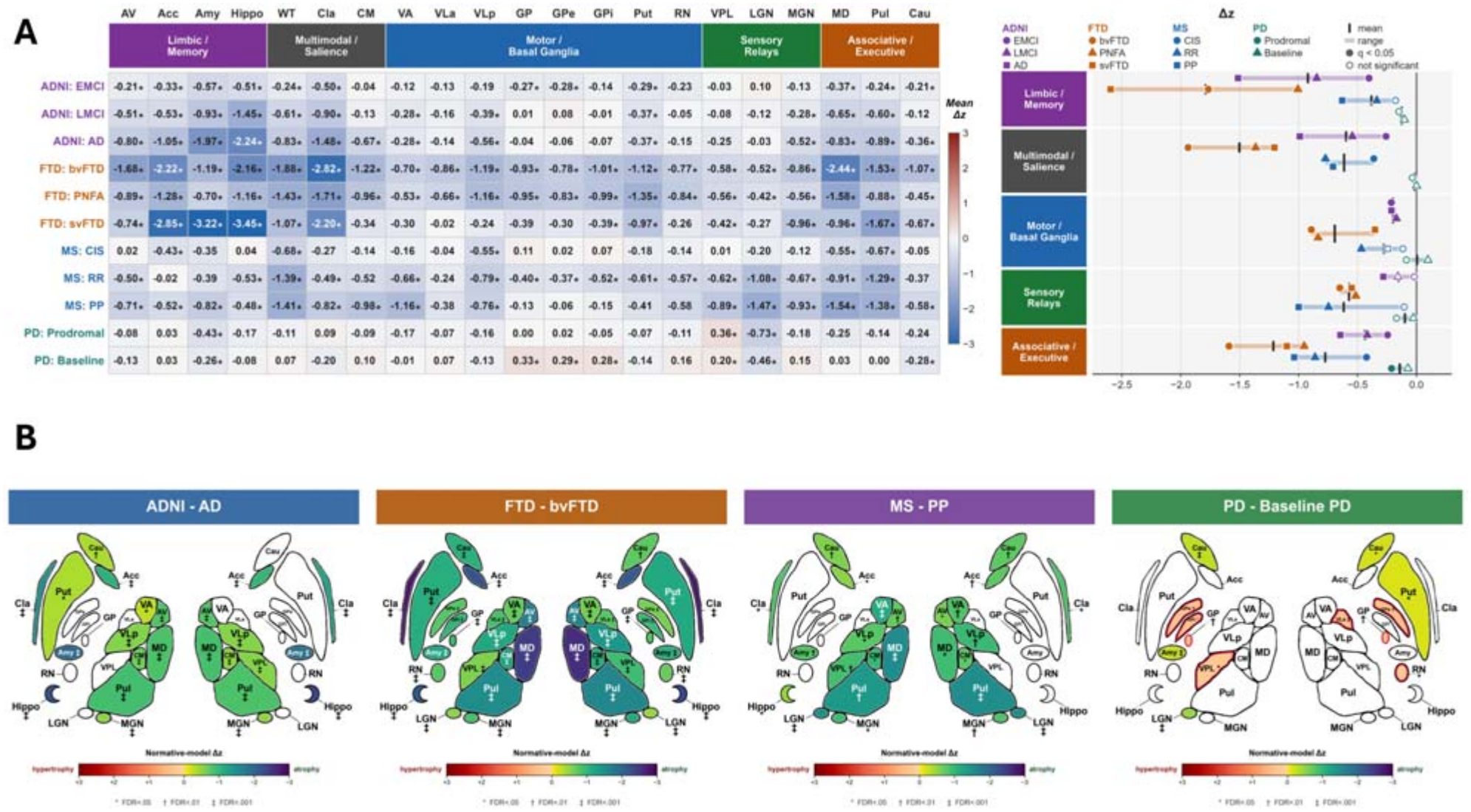
Spatial patterns of volume loss across diseases. **(A)** Heatmap of mean normative Δz, which is the mean difference between patients and controls in z-score, for 21 left-hemisphere nuclei in 11 disease subgroups, with nuclei grouped into five functional networks. The panel on the right shows network Δz. For both, blue represents atrophy and red hypertrophy. * q < 0.05 (Benjamini–Hochberg FDR). **(B)** Normative model Δz maps for Alzheimer’s disease, behavioural variant frontotemporal dementia, primary progressive multiple sclerosis and baseline Parkinson’s disease, with both hemispheres shown. Coloured nuclei are significant and white nuclei are not. Red outlines mark significant increases in volume. Symbols show significance (* FDR < 0.05, † FDR < 0.01, ‡ FDR < 0.001).

Across functional networks, the limbic/memory and multimodal/salience networks showed the largest deviations in AD and FTD, whereas the associative/executive and sensory relay networks, which are largely thalamic were dominated in MS, with limbic involvement smaller. PD was largely spared, with no network significant in baseline patients and only a few nuclei changed, while bvFTD was significant in all five networks. **Fig. 3B** maps these abnormalities, and the other subgroups are in **Supplementary Fig. 3**. Laterality shifts were few and mostly left-sided, such as in progressive non-fluent aphasia where the left putamen, whole thalamus, hippocampus and pulvinar were relatively smaller (**Supplementary Fig. 4**). **Supplementary Fig. 5** shows right-hemisphere Δz, and **Supplementary Fig. 6** shows radar plots of Δz by functional network for all subgroups (left hemisphere).

Moreover, the AD pattern was also seen in the external NACC dataset (**Supplementary Fig. 7**). In both ADNI and NACC, atrophy was largest in the hippocampus (left Δz = −2.24 and −2.30, respectively), amygdala (−1.97 and −1.73) and claustrum (−1.48 and −1.17), followed by the mediodorsal nucleus (−0.83 and −1.35) and pulvinar (−0.89 and −1.25), whereas the red nucleus and globus pallidus were largely spared. The same nuclei were abnormal in mild cognitive impairment in both datasets, although fewer reached significance in NACC (9 vs 13 of 21 left-hemisphere nuclei).

### Divergence timing and shape-volume ordering differ across disease subgroups

As a representative example, the left mediodorsal nucleus in AD first diverged from normal at 67.5 years (Δz = −0.83, n = 72; **Fig. 4A**). Our divergence order closely matched the order from SuStaIn across 11 left-hemisphere structures (Kendall tau-b = 0.96) in AD. Both put the hippocampus and amygdala first, followed by the claustrum and nucleus accumbens as can be seen in **Fig. 4B**. Darker red in the SuStaIn order plot means a higher probability that a structure is abnormal at that stage and in the right the order of involvement from SuStaIn and the normative model, with the diagonal showing near-perfect agreement is also shown (Kendall’s τ-b = 0.96). AD had 11 diverging structures, beginning with the hippocampus (57 years), whereas bvFTD had 21, beginning with the claustrum (46 years). Prodromal PD had four, beginning with the lateral geniculate nucleus (44 years), and PPMS had five, beginning with the mediodorsal nucleus (30 years). Thus the sequences differed across the four representative subgroups (**Fig. 4C**).

**Figure 4.**
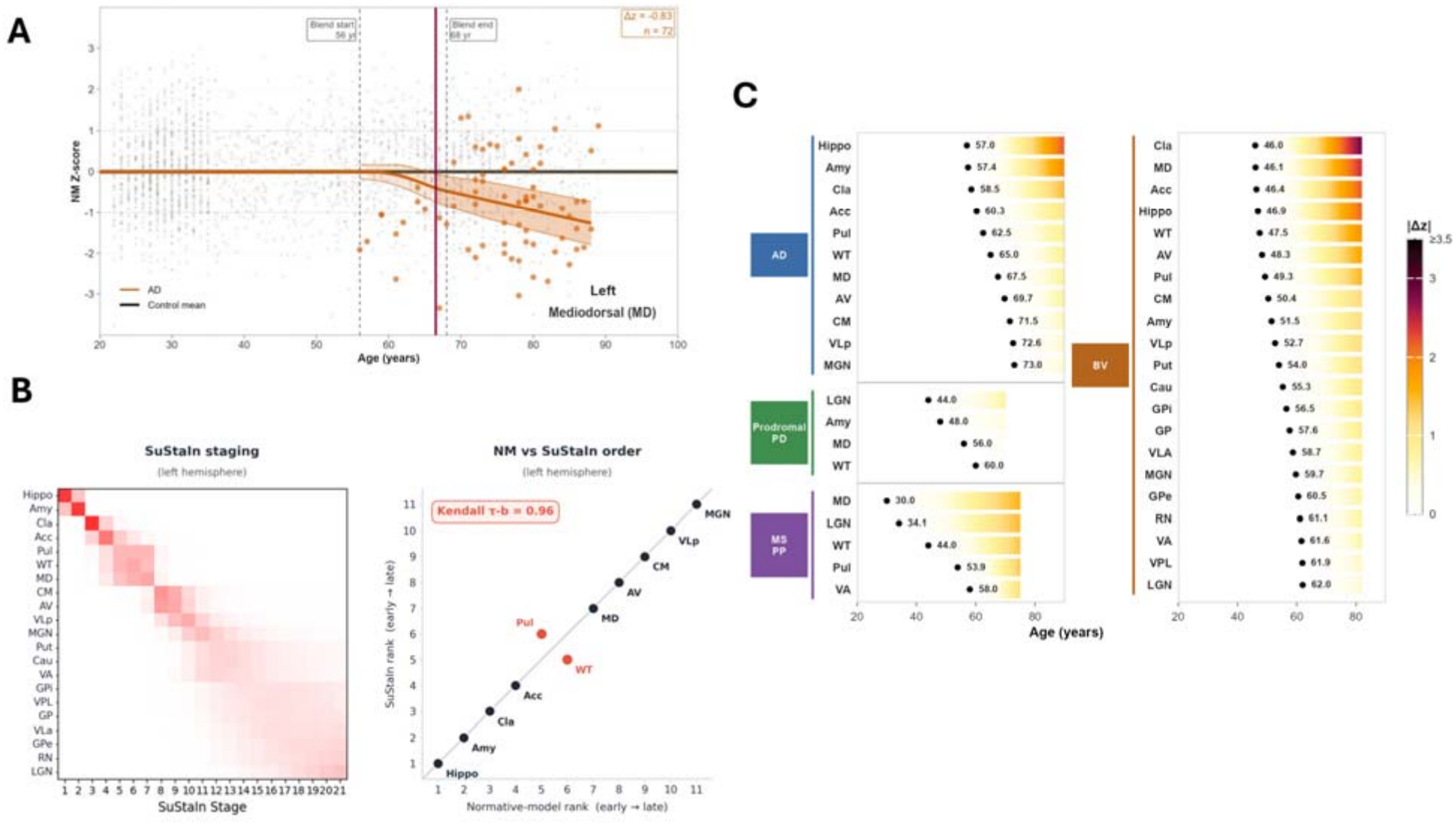
Divergence age and sequence of deep grey matter volume loss. **(A)** Normative z-scores against age for the left mediodorsal nucleus in Alzheimer’s disease. Orange points are patients and grey points are controls. The patient curve shown with its 95% confidence interval was assumed to follow the control mean until an onset age of 56 years and was then blended into the patient fit over 12 years (dashed lines).The maroon line marks the divergence age where the intervals separate and |Δz| stays at or above 0.4 for at least two years. **(B)** Left, SuStaIn sequence of left-hemisphere volume abnormalities. **(C)** Divergence ages (black dots) in four disease subgroups. Colour shows the size of the deviation (|Δz|).

In AD, the order of the nuclei stayed fairly stable under bootstrapping (**Supplementary Fig. 8**). The hippocampus, amygdala, claustrum and nucleus accumbens were reliably first, the centromedian, ventral lateral posterior and medial geniculate nuclei came last, and only the middle thalamic nuclei swapped places. This fits the SuStaIn order in **Fig. 4B**.

### Shape deviations extend beyond corresponding volume abnormalities

Volume was the primary signal and shape added information that volume did not carry in some structures. Using sphericity and minor axis length, shape was the stronger signal in 21 of 231 comparisons and volume in 18 (**Fig. 5A**). Divergence timing did not favour shape, as shape diverged first in 53 comparisons and volume first in 49 (**Fig. 5B**). svFTD was used as a representative example, in which shape deviated in nuclei with little volume change (**Supplementary Fig. 9**). These two measures, one from the ratios and one from the axis lengths, were chosen because both overlapped only modestly with volume, whereas surface area and surface-to-volume ratio were almost fully redundant and were excluded (**Supplementary Fig. 10**). Shape led volume by more than five years in only a few pairs, although it changed without any volume change in several AD, prodromal PD and PPMS pairs (**Supplementary Fig. 11**).

**Figure 5.**
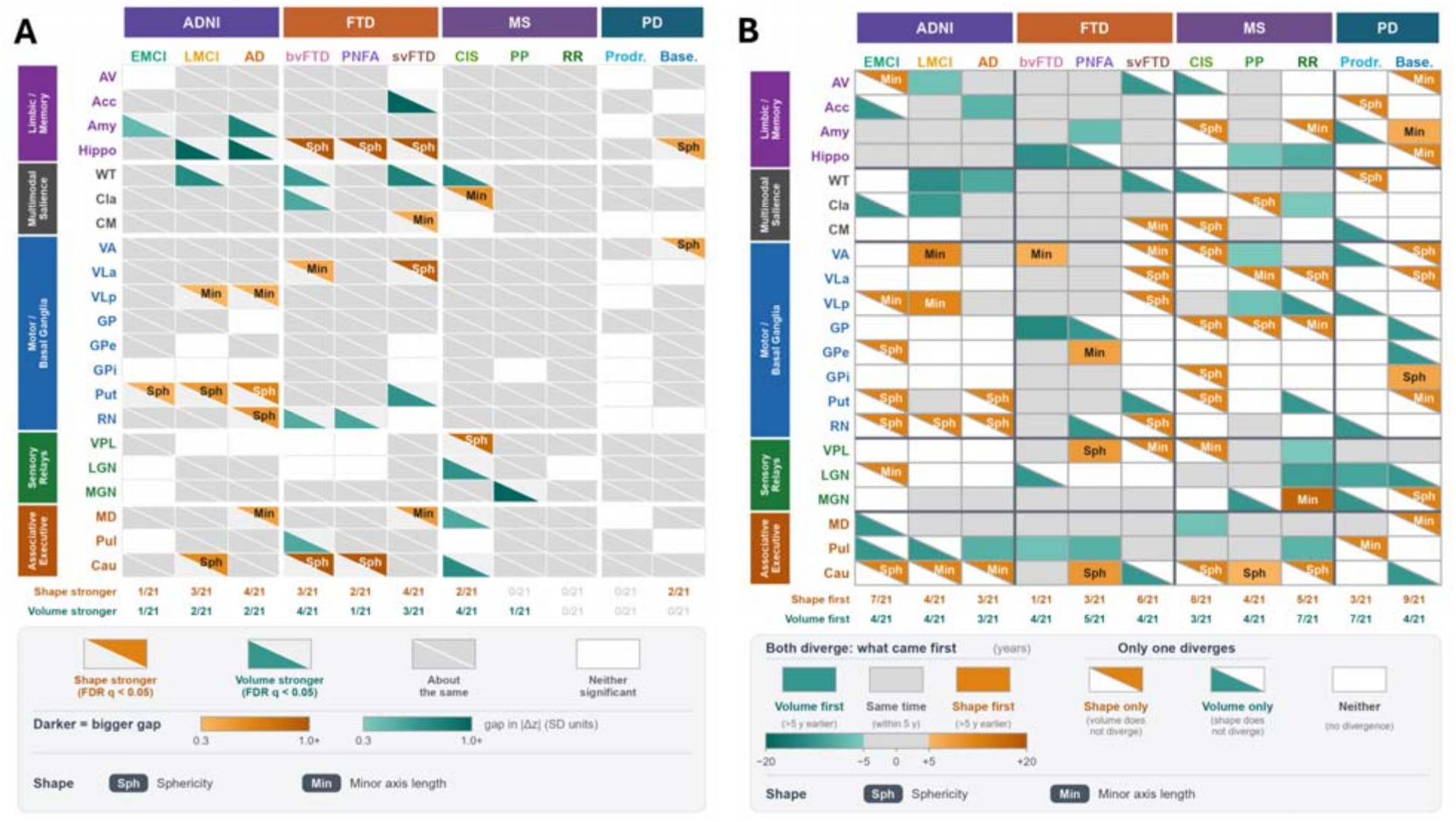
Shape and volume compared by Δ**z and by divergence age. (A)** Split-triangle heatmap of Δz for 21 left-hemisphere nuclei in 11 disease subgroups. Each cell shows volume (lower left) and shape (upper right). Orange means shape has the larger |Δz| and teal means volume does with darker colour for a larger gap (≥ 0.3, FDR q < 0.05). Grey cells are about the same and white cells have no significant deviation. Letters give the shape measure (Sph, sphericity, and Min, minor axis length). Counts below the grid give the number of nuclei out of 21 in each subgroup. **(B)** Split-triangle heatmap of divergence age in the same cells. Teal means volume diverged more than five years before shape, orange means the reverse, and grey means within five years. Single triangles mark nuclei where only shape (orange) or only volume (teal) diverges. White cells show no divergence.

### Disease subgroups cluster by pattern of volume loss

Hierarchical clustering of left hemisphere volume deviations grouped the subgroups by disease in the dendrogram (shown in **Fig. 6A**). The AD subgroups were most alike (mean r = 0.81), and semantic variant FTD joined them (r = 0.91 with AD) whereas the behavioural and non-fluent aphasia variants formed their own pair (r = 0.76). Prodromal and baseline PD paired together (r = 0.71), while the MS subgroups were less alike (mean r = 0.57). A shared component (slope > 1) was found in the hippocampus, claustrum, whole thalamus and mediodorsal nucleus. Loss was seen to be disproportionate in limbic structures in AD (hippocampus, amygdala) and FTD (hippocampus, amygdala, accumbens), and in the ventral anterior nucleus and lateral geniculate nucleus in MS, but no disproportionate loss was found in PD (**Fig. 6B**).

**Figure 6.**
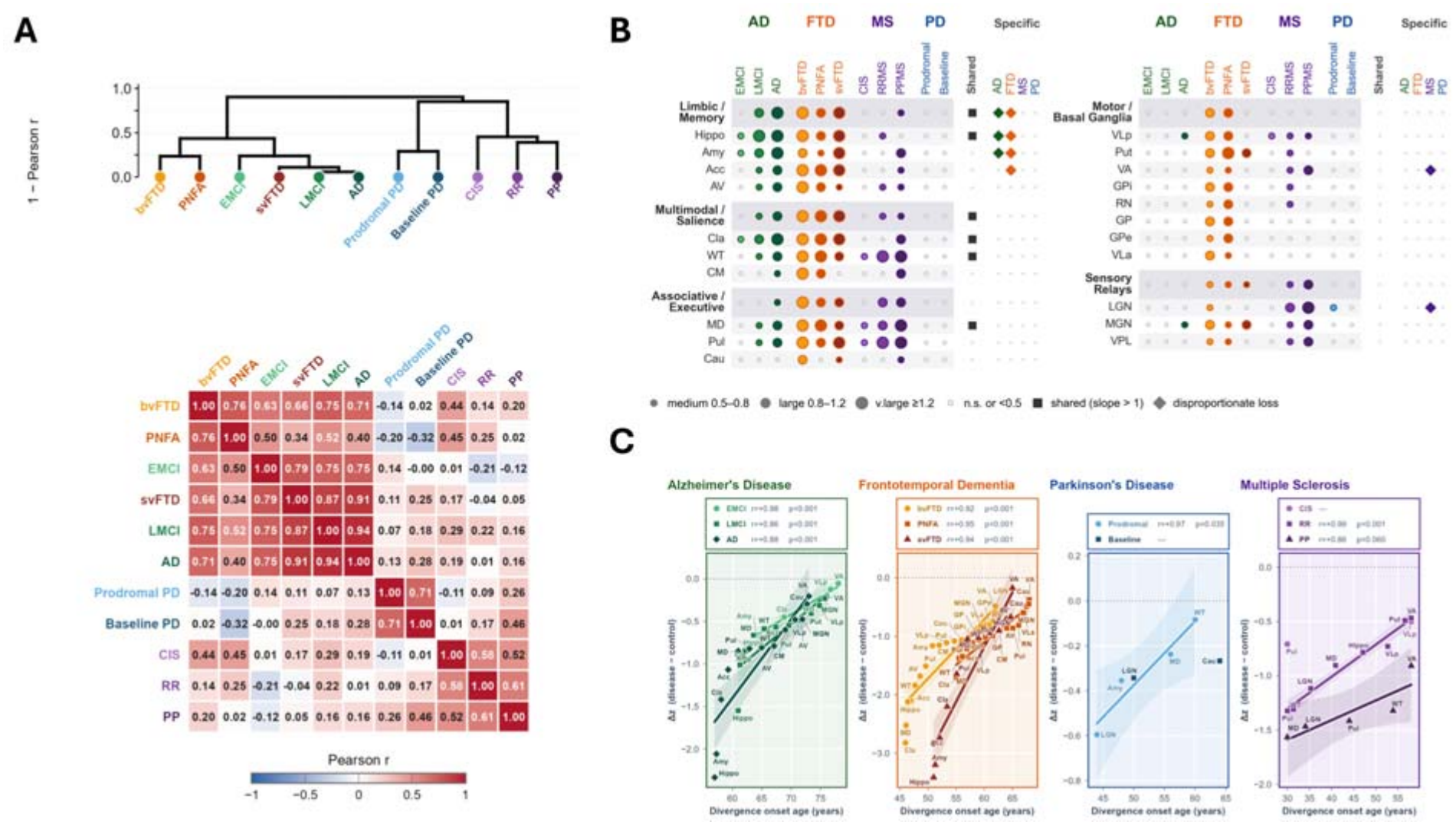
Disease similarity and divergence age. (A) Dendrogram and correlation matrix of left-hemisphere volume Δz across 11 disease subgroups. Subgroups were clustered by 1 − Pearson r (UPGMA). **(B)** Nuclear level involvement across disease stages with nuclei grouped by functional network. Circle size indicates effect size: medium (0.5 to 0.8), large (0.8 to 1.2) and very large (≥1.2). Small open circles denote effects that were not significant or <0.5 (C) Δz against divergence age in each disease, with one point per structure. Lines show linear fits with 95% confidence intervals, with r and P values for each subgroup. Structures that diverged earlier showed larger volume loss.

Earlier divergence went with larger deficits (**Fig. 6C**), with r between 0.86 and 0.99 in early and late MCI, AD, all three FTD variants, prodromal PD (P = 0.035) and relapsing-remitting MS. Primary progressive MS showed the same direction but was not significant (r = 0.86, P = 0.060).

PCA (**Supplementary Fig. 12**) was broadly consistent with the hemispheric clustering. PC1 (left 67.8%, right 66.4% of variance) mainly reflected overall atrophy: highest in bvFTD and svFTD, near controls in PD, successively higher from EMCI to LMCI to AD, and higher in RRMS and PPMS than CIS. PC2 (21.2%, 22.4%) contrasted hippocampus, amygdala and accumbens with most other structures, aligning svFTD with AD and LMCI. bvFTD and PNFA fell on the same PC2 side as RRMS and PPMS, despite weak left-hemisphere correlations with them (r = 0.02–0.25). Network-level analyses also showed a similar structure.

### Limbic regions relate most strongly to cognition in AD and FTD

In AD, combined left and right limbic network volume correlated with memory (ADNI-MEM, adjusted r = 0.31, q < 0.001) and global cognition (ADAS-Cog 13, r = 0.30), mainly through the hippocampus (r = 0.30 and 0.27) (**Fig. 7**). In bvFTD, limbic volume related to naming (r = 0.38) whereas digit span backward related to the multimodal salience and motor networks (r = 0.37 and 0.39) which are most strongly in the ventral lateral posterior nucleus (r = 0.47). The non-fluent aphasia and semantic variants showed no significant associations on the other hand. In MS (CIS, RRMS and PPMS combined), processing speed (CSCT) related to the motor and multimodal salience networks (r = 0.36 and 0.35) and verbal memory (CVLT) to the multimodal salience and associative executive networks (r = 0.37 and 0.38), whereas the limbic network and visuospatial memory (BVMT-R) showed no significant association. When analysed by stage and hemisphere, significant associations were left-sided and appeared in early and late MCI and behavioural variant FTD, but not in PD (**Supplementary Fig. 13**).

**Figure 7.**
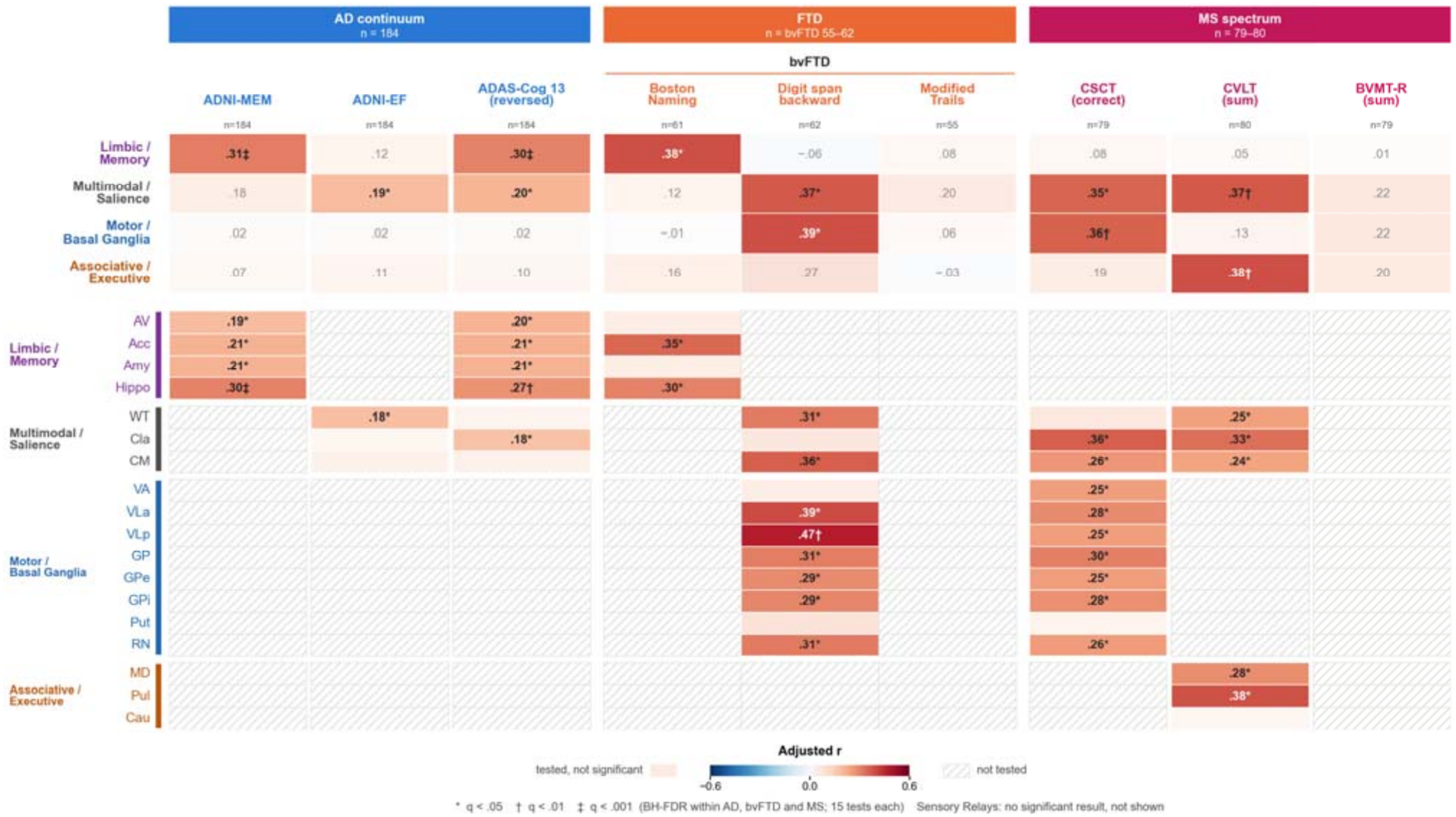
Deep grey matter volume and cognition in Alzheimer’s disease, Frontotemporal dementia and Multiple Sclerosis. Adjusted (partial) correlations between bilateral normative volume z-scores and test scores in patients. Higher scores mean better performance (ADAS-Cog 13 reversed). Models were adjusted for age, sex and education in AD and FTD, plus diagnosis in AD and MS (CIS, RRMS, PPMS pooled). Top rows: functional networks (mean z-score of their nuclei); Sensory Relays showed no significant result and is not shown. Lower rows: nuclei of networks that passed correction. Faded cells were tested but not significant; hatched cells were not tested. Sample sizes are under each column. * q < 0.05, † q < 0.01, ‡ q < 0.001 (Benjamini–Hochberg FDR within AD, bvFTD and MS, 15 tests each).

## Discussion

To our knowledge, this is the first study to compare atrophy across four neurological diseases within one framework, differing from earlier published work^9^, in building NMs of both volumes and shape features of a comprehensive set of DGM nuclei.^9,32,53–58^ Several findings emerged: first, NM identified abnormalities that the traditional case-control comparison missed such as that in the putamen and pulvinar in early MCI and in the caudate and ventral posterolateral nucleus in prodromal PD. Second, volume was the clearest signal, with the hippocampus and amygdala disproportionately affected in AD and FTD, the nucleus accumbens in FTD, the ventral anterior and lateral geniculate nuclei in PPMS, and the claustrum and mediodorsal nucleus affected in AD, FTD and MS, with the lateral geniculate nucleus also affected in prodromal PD. Third, shape sometimes showed changes that volume did not, but volume still remained the dominant phenotype. Fourth, the diseases did not all start to depart from normal aging at the same age or in those same regions, however a few nuclei such as the mediodorsal nuclei were found to have been affected across almost all diseases. So, the deep grey matter involvement is partly shared across the diseases and partly specific to each. Fifth, deviations in individual nuclei showed modest associations with neuropsychological performance, most clearly for memory in AD, working memory in behavioural variant FTD and processing speed in MS.

All four diseases studied showed DGM atrophy, spanning the thalamic nuclei, basal nuclei and limbic structures, but with a wider pattern specific to each disease. The extent of involvement was greatest in FTD, and least in PD in which showed relative preservation of DGM apart from the lateral geniculate nucleus and hypertrophy of several basal nuclei. Across the functional networks, limbic and multimodal nuclei were most affected in AD and FTD, and FTD also involved the basal nuclei. In MS, the associative and sensory relay thalamic networks were affected most while limbic and basal nuclei were relatively spared.

The advantage of NM over the conventional case-control comparison reflects a better reference and not a comparison at the level of the individual, since groups were still compared using mean deviation scores. The NM was built from a large pooled sample of healthy controls and adjusted for age, sex, ICV and site, so expected values were estimated more precisely than from the small control group of a single cohort, and variance unrelated to disease was removed before patients were compared with controls.^53–58^ Previous normative studies have also described considerable variation in brain anatomy within clinical groups in AD, FTD, MS and PD.^54–58^ Individual nuclei were examined using a multi-atlas segmentation pipeline.^1,36,37^

At the network level, DGM involvement was concentrated in the limbic and multimodal networks in AD and FTD and in the associative and sensory relay thalamic networks in MS. AD atrophy was greatest in the hippocampus and amygdala^69,70^ and extended to the anterior and mediodorsal thalamic nuclei,^15,21^ consistent with spread through the Papez circuit.^16^ FTD showed the greatest atrophy, centred on the claustrum, mediodorsal nucleus and limbic structures, in keeping with reports of mediodorsal involvement in every FTD subtype^3,19,20^ and frontal-subcortical and temporo-limbic involvement.^71,72^ In MS, the pulvinar, lateral geniculate nucleus and mediodorsal nucleus were most affected, consistent with early and persistent thalamic involvement.^6,7,73–75^ Deviations increased from early MCI to AD and from CIS to PPMS, indicating accumulation along the disease continuum. PD showed the least and most variable abnormalities, without thalamic involvement, although putamen and amygdala atrophy^30^ and intralaminar thalamic neuronal loss^31^ have been reported. PD was the only disease with hypertrophy, in the ventral posterolateral nucleus and several basal nuclei, in line with reports of larger ventral lateral anterior and posterolateral nuclei and lateral globus pallidus,^76,77^ regions linked through the pallidothalamic pathway as one motor circuit.^77^

In the independent external cohort (NACC), a pattern closely similar to that in ADNI was observed, with the hippocampus, amygdala, mediodorsal and pulvinar nuclei most affected, and NACC MCI was most similar to late-stage ADNI MCI, which supports the generalisability of these findings across scanners, protocols and recruitment. Laterality effects were also observed to be modest, mostly left-sided and far fewer than bilateral volume effects, so atrophy in these groups is largely symmetric. The left-sided pattern is consistent with PNFA and semantic variant, in which atrophy tends to start in the left hemisphere,^78^ and the left ventral lateral posterior finding in early MCI is in agreement with Young et al.^9^ The FTD subtype and MS groups are small, so these findings should be regarded as exploratory.

The age at which each nucleus began to diverge from normal ageing was also estimated. In AD, the hippocampus and amygdala diverged first in both hemispheres, followed by the claustrum and nucleus accumbens, an order that closely matched that of SuStaIn, an independent event-based model applied to the same data (Kendall’s τ-b = 0.96 for the left hemisphere),^62^ and was unchanged across a wide range of estimation windows, indicating that the model is stable with respect to this choice. Early thalamic change in FTD, PD and MS is consistent with earlier work,^3,4,10,23,26–28^ and structures that diverge first may therefore be the best targets for earlier detection and tracking, although this needs testing in longitudinal cohorts.

Shape measurements added a second level of structural information, but it complemented volume and did not replace it and volume remained the stronger signal. Where volume loss was already large such as the hippocampus and amygdala in AD, volume dominated and shape added little. In earlier or milder stages such as that in early MCI, CIS and baseline PD, shape changes more often emerged first or were detected without a volume change, suggesting that shape can capture subtle morphological change before measurable volume loss. In AD, bvFTD, prodromal PD and PPMS, shape was also found to change several years before volume in individual structures, most consistently in the caudate and the motor thalamic nuclei, and also in the hippocampus and medial geniculate nucleus^47–50^. Tissue may be lost unevenly at first which can alter shape before overall volume changes. Shape may therefore be used as an early marker while volume captures most of the change once atrophy is established, although longitudinal data are needed to confirm this. The five-year threshold used to define a lead was arbitrary, so lead times are approximate, and diagnostic utility was not tested.

The claustrum is a thin sheet of grey matter, less than half a percent of the volume of the isocortex,^79^ which makes it hard to resolve and easy to overlook.^12,80^ Segmentation of the claustrum and characterizing its involvement across diseases is also a novel aspect of this work. To date, claustral segmentation is restricted to a few specialized packages and not part of standard segmentation tools like FreeSurfer or FSL^33,34^. Its form has mostly been described in post-mortem and comparative studies,^21,79,80^ and to our knowledge this is the first in vivo measurement of claustral shape across neurological diseases. Claustral volume loss was of the same order as that of the hippocampus and amygdala, the structures most affected in AD and FTD, and exceeded it in bvFTD and PNFA. Claustral shape changes followed the direction of volume loss but were smaller suggesting that shape adds only modestly to volume here.

The hierarchical clustering of volume deviations broadly followed clinical diagnosis and suggests that DGM involvement carries disease specific information. The dendrogram separation of AD and FTD from PD and MS points to a limbic weighted pattern shared by the dementias that is absent in PD and MS, while the looser grouping of the MS subgroups may reflect more variable involvement across disease stages. The semantic variant of FTD aligned with AD rather than the other FTD variants possibly because like AD it first diverged in the hippocampus and amygdala.^15,18^ Principal component analysis further showed that the main axis of variation reflected overall limbic weighted atrophy, while a second axis separated limbic predominant disease (AD and svFTD) from disease with relatively more motor, sensory and associative involvement (bvFTD, PNFA, RRMS and PPMS). The disease groups therefore differed in the distribution of DGM atrophy across nuclei as well as in its overall severity.

In AD, memory and global cognition were linked mainly to the limbic network, through the hippocampus and amygdala. Within the thalamus itself, only the anteroventral nucleus remained associated with cognition after overall thalamic size was accounted for and thus this supports its role in the memory circuit rather than as a marker of general atrophy,^16,17,81^ and this also fits with the thalamic change seen before symptoms in familial AD^82^ and with the association of thalamic subnuclei atrophy with clinical features in AD and amyloid-positive MCI.^83^ In bvFTD, naming was related to temporal-limbic regions^84^ and digit span backward to the thalamus, including the centromedian nucleus, which is involved across FTD subtypes.^19^ In MS, processing speed and verbal learning were related to thalamic nuclei^68^. These associations were modest, cross-sectional and exploratory but they also show that nuclear measures can be tied to specific cognitive domains which whole structure volumes may obscure. Nuclear deviations may thus serve as imaging markers of memory decline in AD, executive dysfunction in bvFTD and slowed processing in MS and also could help to stratify patients in trials but this needs testing in longitudinal cohorts. In PD, few associations were observed, consistent with the largely preserved cognition^85^.

Several limitations should be considered. All our analyses were cross-sectional, and divergence age was estimated from group-level cross-sectional data. While Planche et al. validated a simpler version of this divergence age approach by comparing against longitudinal data in AD,^8,15,18^ providing preliminary support for using this approach, further validations against longitudinal data is needed for other diseases. Site was included as a covariate in every NM, but the seven cohorts differed in scanners, protocols and recruitment so residual site effects may remain. Group sizes and age ranges differed especially for primary progressive MS and some FTD variants, which thus limits the precision of divergence ages.

Future work will extend this framework to genetic AD and FTD cohorts and also use longitudinal data including conversion data from MCI to AD, to test whether the nuclear changes track progression within individuals. Structural covariance networks linking the deep grey matter nuclei with frontal regions will also be examined to clarify how nuclear changes relate to cortical involvement, particularly in FTD.

## Conclusion

DGM involvement was found to be common to Alzheimer’s disease, Frontotemporal dementia, Multiple Sclerosis and Parkinson’s disease, but its pattern was specific to each disease, largest in Frontotemporal dementia and smallest in Parkinson’s disease. The hippocampus, amygdala and claustrum were most affected in Alzheimer’s disease and Frontotemporal dementia, the pulvinar and lateral geniculate nucleus in multiple sclerosis, and the lateral geniculate nucleus in Parkinson’s disease. Normative modelling detected abnormalities of the putamen and pulvinar in early mild cognitive impairment, and of the caudate and ventral posterior lateral nucleus in prodromal Parkinson’s disease, that case-control comparison missed. Volume was the clearest signal, with shape preceding volume loss in the caudate and motor thalamic nuclei. The structures that diverge first are the most promising targets for early detection and monitoring, and volume and shape together in a normative model give a clearer picture than either alone. Limbic volumes were related to memory in Alzheimer’s disease and to naming in frontotemporal dementia, and thalamic volumes to working memory in frontotemporal dementia and to processing speed in multiple sclerosis.

## Ethics statement

This study was a secondary analysis of previously collected, de-identified data from ADNI, NIFD, PPMI, OASIS-3, HCP-Young Adult, HCP-Aging, NACC and three multiple sclerosis cohorts at the University of Bordeaux (MICROSEP, NCT03692975; AUBACOG, NCT03768648; PROCOG, NCT03455582). Each original study was approved by its institutional review board or ethics committee, and all participants provided written informed consent. The multiple sclerosis studies at the University of Bordeaux were approved by the relevant French ethics committee, and all participants gave written informed consent for the use of their data in research.

## Data availability

Data from ADNI (adni.loni.usc.edu), NIFD/FTLDNI (https://ida.loni.usc.edu/collaboration/access/appLicense.jsp), PPMI (ppmi-info.org), OASIS-3 (oasis-brains.org), HCP-Young Adult and HCP-Aging (humanconnectome.org) and NACC (naccdata.org) are available to qualified researchers on application to the respective data access committees. The Bordeaux multiple sclerosis data are available from the corresponding author upon reasonable request, subject to ethics approval and data-sharing agreements.

## Acknowledgements

Data used in this study were obtained from the Alzheimer’s Disease Neuroimaging Initiative (ADNI), Frontotemporal Lobar Degeneration Neuroimaging Initiative (FTLDNI/NIFD), Parkinson’s Progression Markers Initiative (PPMI), Open Access Series of Imaging Studies (OASIS-3), Human Connectome Project Young Adult (HCP-YA), and Human Connectome Project Aging (HCP-Aging) and the National Alzheimer’s Coordinating Center (NACC). We gratefully acknowledge the investigators, staff and participants of these initiatives for the collection and provision of these data. Multiple sclerosis data were obtained from three cohorts at the University of Bordeaux and CHU de Bordeaux, France: MICROSEP (clinically isolated syndrome; NCT03692975), AUBACOG (relapsing-remitting MS; NCT03768648) and PROCOG (primary progressive MS; NCT03455582). We thank the participants, investigators and research personnel involved in these studies.

Data collection and sharing for ADNI were funded by the National Institute on Aging (U19 AG024904), with additional support from the National Institute of Biomedical Imaging and Bioengineering, the Canadian Institutes of Health Research and private-sector contributors through the Foundation for the National Institutes of Health. FTLDNI/NIFD was supported by NIH grant R01 AG032306. PPMI data were obtained from the PPMI database (RRID:SCR_006431), supported by the Michael J. Fox Foundation for Parkinson’s Research and its funding partners. OASIS-3 data were provided by the OASIS-3 initiative (Principal Investigators: T. Benzinger, D. Marcus and J. Morris), supported by NIH funding. The National Alzheimer’s Coordinating Center (NACC) database is funded by NIA/NIH grant U24 AG072122, with data contributed by NIA-funded Alzheimer’s Disease Research Centers. HCP-YA and HCP-Aging data were supported by NIH grants U54 MH091657 and U01 AG052564, respectively.

## Funding

This work was supported by the National Institutes of Health–National Institute on Aging (NIH/NIA; R03 AG070750, R01 AG072669 and R21 AG087392) and the National Institute of Biomedical Imaging and Bioengineering (NIBIB; R01 EB032674). Data used in this study were additionally obtained from ADNI, FTLDNI/NIFD, PPMI, OASIS-3 and the Human Connectome Project, which are supported by their respective funding agencies and consortium partners as detailed in the corresponding dataset acknowledgements.

The multiple sclerosis cohorts were supported by the French government’s France 2030 programme through the University of Bordeaux RRI “IMPACT”. MICROSEP received support from the Translational Research and Advanced Imaging Laboratory of Excellence (TRAIL; ANR-10-LABX-57), AUBACOG was supported by a grant from Genzyme, and PROCOG was supported by a grant from Roche. Thomas Tourdias received financial support from the Institut Hospitalo-Universitaire (IHU) Precision & Global Vascular Brain Health Institute–Vascular Brain Health Institute (VBHI), funded by the France 2030 initiative (ANR-23-IAHU-0001).

## Competing interests

The authors report no competing interests.

## Supplementary material

Supplementary material is available online alongside the preprint at bioRxiv.

## Abbreviations

Not applicable - abbreviations are defined at first use in the text

## Notes

### Competing Interest Statement

The authors have declared no competing interest.

## References

1. Saranathan M, Cogliandro G, Hicks T, et al. Comprehensive Segmentation of Deep Grey Nuclei From Structural MRI Data. Human Brain Mapping. 2025;46(14):e70350. doi:10.1002/hbm.70350

2. De Jong LW, Van Der Hiele K, Veer IM, et al. Strongly reduced volumes of putamen and thalamus in Alzheimer’s disease: an MRI study. Brain. 2008;131(12):3277–3285. doi:10.1093/brain/awn278

3. Bocchetta M, Malpetti M, Todd EG, Rowe JB, Rohrer JD. Looking beneath the surface: the importance of subcortical structures in frontotemporal dementia. Brain Communications. 2021;3(3):fcab158. doi:10.1093/braincomms/fcab158

4. Obeso JA, Rodriguez-Oroz MC, Rodriguez M, et al. Pathophysiology of the basal ganglia in Parkinson’s disease. Trends in Neurosciences. 2000;23:S8–S19. doi:10.1016/S1471-1931(00)00028-8

5. Minagar A, Barnett MH, Benedict RHB, et al. The thalamus and multiple sclerosis: Modern views on pathologic, imaging, and clinical aspects. Neurology. 2013;80(2):210–219. doi:10.1212/WNL.0b013e31827b910b

6. Koubiyr I, Yamamoto T, Blyau S, et al. Vulnerability of Thalamic Nuclei at CSF Interface During the Entire Course of Multiple Sclerosis. Neurol Neuroimmunol Neuroinflamm. 2024;11(3):e200222. doi:10.1212/NXI.0000000000200222

7. Blyau S, Koubiyr I, Saranathan M, et al. Differential vulnerability of thalamic nuclei in multiple sclerosis. Mult Scler. 2023;29(2):295–300. doi:10.1177/13524585221114247

8. Planche V, Su JH, Mournet S, et al. White-matter-nulled MPRAGE at 7T reveals thalamic lesions and atrophy of specific thalamic nuclei in multiple sclerosis. Mult Scler. 2020;26(8):987–992. doi:10.1177/1352458519828297

9. Young TR, Kumar VJ, Saranathan M. Normative Modeling of Thalamic Nuclear Volumes and Characterization of Lateralized Volume Alterations in Alzheimer’s Disease Versus Schizophrenia. Biological Psychiatry: Cognitive Neuroscience and Neuroimaging. 2025;10(7):726–739. doi:10.1016/j.bpsc.2024.08.006

10. Halliday GM. Thalamic changes in Parkinson’s disease. Parkinsonism & Related Disorders. 2009;15:S152–S155. doi:10.1016/S1353-8020(09)70804-1

11. Parent A, Hazrati LN. Functional anatomy of the basal ganglia. I. The cortico-basal ganglia-thalamo-cortical loop. Brain Research Reviews. 1995;20(1):91–127. doi:10.1016/0165-0173(94)00007-C

12. Crick FC, Koch C. What is the function of the claustrum? Phil Trans R Soc B. 2005;360(1458):1271–1279. doi:10.1098/rstb.2005.1661

13. Ossenkoppele R, Singleton EH, Groot C, et al. Research Criteria for the Behavioral Variant of Alzheimer Disease: A Systematic Review and Meta-analysis. JAMA Neurol. 2022;79(1):48. doi:10.1001/jamaneurol.2021.4417

14. Dickerson BC, Atri A, Clevenger C, et al. The Alzheimer’s Association clinical practice guideline for the Diagnostic Evaluation, Testing, Counseling, and Disclosure of Suspected Alzheimer’s Disease and Related Disorders (DETeCD-ADRD): Executive summary of recommendations for specialty care. Alzheimer’s & Dementia. 2025;21(1):e14337. doi:10.1002/alz.14337

15. Planche V, Manjon JV, Mansencal B, et al. Structural progression of Alzheimer’s disease over decades: the MRI staging scheme. Brain Communications. 2022;4(3):fcac109. doi:10.1093/braincomms/fcac109

16. Aggleton JP, Pralus A, Nelson AJD, Hornberger M. Thalamic pathology and memory loss in early Alzheimer’s disease: moving the focus from the medial temporal lobe to Papez circuit. Brain. 2016;139(7):1877–1890. doi:10.1093/brain/aww083

17. Braak H, Braak E. Alzheimer’s disease affects limbic nuclei of the thalamus. Acta Neuropathol. 1991;81(3):261–268. doi:10.1007/BF00305867

18. Planche V, Mansencal B, Manjon JV, et al. Anatomical MRI staging of frontotemporal dementia variants. Alzheimer’s & Dementia. 2023;19(8):3283–3294. doi:10.1002/alz.12975

19. Bocchetta M, Iglesias JE, Neason M, Cash DM, Warren JD, Rohrer JD. Thalamic nuclei in frontotemporal dementia: Mediodorsal nucleus involvement is universal but pulvinar atrophy is unique to *C9orf72*. Human Brain Mapping. 2020;41(4):1006–1016. doi:10.1002/hbm.24856

20. Bocchetta M, Gordon E, Cardoso MJ, et al. Thalamic atrophy in frontotemporal dementia — Not just a C9orf72 problem. NeuroImage: Clinical. 2018;18:675–681. doi:10.1016/j.nicl.2018.02.019

21. Banerjee A, Yang F, Dutta J, Cacciola A, Hornberger M, Saranathan M. Atrophy patterns of deep gray matter nuclei in Alzheimer’s disease and frontotemporal dementia. Journal of Alzheimer’s Disease. 2025;108(4):1760–1777. doi:10.1177/13872877251390386

22. Rohrer JD, Rosen HJ. Neuroimaging in frontotemporal dementia. International Review of Psychiatry. 2013;25(2):221–229. doi:10.3109/09540261.2013.778822

23. Coupé P, Planche V, Mansencal B, et al. Lifespan neurodegeneration of the human brain in multiple sclerosis. Human Brain Mapping. 2023;44(17):5602–5611. doi:10.1002/hbm.26464

24. Magliozzi R, Fadda G, Brown RA, et al. “Ependymal-in” Gradient of Thalamic Damage in Progressive Multiple Sclerosis. Annals of Neurology. 2022;92(4):670–685. doi:10.1002/ana.26448

25. Ontaneda D, Raza PC, Mahajan KR, et al. Deep grey matter injury in multiple sclerosis: a NAIMS consensus statement. Brain. 2021;144(7):1974–1984. doi:10.1093/brain/awab132

26. Mey GM, Evonuk KS, Chappell MK, et al. Visual imaging as a predictor of neurodegeneration in experimental autoimmune demyelination and multiple sclerosis. acta neuropathol commun. 2022;10(1):87. doi:10.1186/s40478-022-01391-y

27. Bakshi R, Thompson AJ, Rocca MA, et al. MRI in multiple sclerosis: current status and future prospects. The Lancet Neurology. 2008;7(7):615–625. doi:10.1016/S1474-4422(08)70137-6

28. Houtchens MK, Benedict RHB, Killiany R, et al. Thalamic atrophy and cognition in multiple sclerosis. Neurology. 2007;69(12):1213–1223. doi:10.1212/01.wnl.0000276992.17011.b5

29. Batista S, Zivadinov R, Hoogs M, et al. Basal ganglia, thalamus and neocortical atrophy predicting slowed cognitive processing in multiple sclerosis. J Neurol. 2012;259(1):139–146. doi:10.1007/s00415-011-6147-1

30. Vo A, Tremblay C, Rahayel S, et al. Global network and local vulnerabilities underlie brain atrophy across Parkinson’s disease stages. Brain. 2026;149(7):2380–2394. doi:10.1093/brain/awaf432

31. Henderson JM. Loss of thalamic intralaminar nuclei in progressive supranuclear palsy and Parkinson’s disease: clinical and therapeutic implications. Brain. 2000;123(7):1410–1421. doi:10.1093/brain/123.7.1410

32. Huang AS, Kang K, Vandekar S, Rogers BP, Heckers S, Woodward ND. Lifespan development of thalamic nuclei and characterizing thalamic nuclei abnormalities in schizophrenia using normative modeling. Neuropsychopharmacol. 2024;49(10):1518–1527. doi:10.1038/s41386-024-01837-y

33. Fischl B. FreeSurfer. NeuroImage. 2012;62(2):774-781. doi:10.1016/j.neuroimage.2012.01.021

34. Jenkinson M, Beckmann CF, Behrens TEJ, Woolrich MW, Smith SM. FSL. NeuroImage. 2012;62(2):782-790. doi:10.1016/j.neuroimage.2011.09.015

35. Feng X, Deistung A, Dwyer MG, et al. An improved FSL-FIRST pipeline for subcortical gray matter segmentation to study abnormal brain anatomy using quantitative susceptibility mapping (QSM). Magnetic Resonance Imaging. 2017;39:110–122. doi:10.1016/j.mri.2017.02.002

36. Su JH, Thomas FT, Kasoff WS, et al. Thalamus Optimized Multi Atlas Segmentation (THOMAS): fast, fully automated segmentation of thalamic nuclei from structural MRI. NeuroImage. 2019;194:272–282. doi:10.1016/j.neuroimage.2019.03.021

37. Vidal JP, Danet L, Péran P, et al. Robust thalamic nuclei segmentation from T1-weighted MRI using polynomial intensity transformation. Brain Struct Funct. 2024;229(5):1087–1101. doi:10.1007/s00429-024-02777-5

38. Williams B, Nguyen D, Vidal JP, Saranathan M. Thalamic nuclei segmentation from T1-weighted MRI: Unifying and benchmarking state-of-the-art methods. Imaging Neuroscience. 2024;2:imag-2-00166. doi:10.1162/imag_a_00166

39. Argyropoulos GPD, Butler CR, Saranathan M. Toward reliable thalamic segmentation: an evaluation of automated methods for structural MRI. Brain Struct Funct. 2026;231(7):102. doi:10.1007/s00429-026-03163-z

40. Jakimovski D, Bergsland N, Dwyer MG, et al. Long-standing multiple sclerosis neurodegeneration: volumetric magnetic resonance imaging comparison to Parkinson’s disease, mild cognitive impairment, Alzheimer’s disease, and elderly healthy controls. Neurobiology of Aging. 2020;90:84–92. doi:10.1016/j.neurobiolaging.2020.02.002

41. Möller C, Dieleman N, Van Der Flier WM, et al. More Atrophy of Deep Gray Matter Structures in Frontotemporal Dementia Compared to Alzheimer’s Disease. JAD. 2015;44(2):635–647. doi:10.3233/JAD-141230

42. Looi JCL, Svensson L, Lindberg O, et al. Putaminal Volume in Frontotemporal Lobar Degeneration and Alzheimer Disease: Differential Volumes in Dementia Subtypes and Controls. AJNR Am J Neuroradiol. 2009;30(8):1552–1560. doi:10.3174/ajnr.A1640

43. Almeida OP, Burton EJ, McKeith I, Gholkar A, Burn D, O’Brien JT. MRI Study of Caudate Nucleus Volume in Parkinson’s Disease with and without Dementia with Lewy Bodies and Alzheimer’s Disease. Dement Geriatr Cogn Disord. 2003;16(2):57–63. doi:10.1159/000070676

44. Watson R, Colloby SJ, Blamire AM, O’Brien JT. Subcortical volume changes in dementia with Lewy bodies and Alzheimer’s disease. A comparison with healthy aging. International Psychogeriatrics. 2016;28(4):529–536. doi:10.1017/S1041610215001805

45. Mäki-Marttunen V, Nerland S, Jørgensen KN, et al. Thalamic nuclei volumes across psychiatric and neurological disorders: a multi-site magnetic resonance imaging study. Transl Psychiatry. 2026;16(1):337. doi:10.1038/s41398-026-04076-5

46. Costafreda SG, Dinov ID, Tu Z, et al. Automated hippocampal shape analysis predicts the onset of dementia in mild cognitive impairment. NeuroImage. 2011;56(1):212–219. doi:10.1016/j.neuroimage.2011.01.050

47. Looi JCL, Walterfang M, Styner M, et al. Shape analysis of the neostriatum in frontotemporal lobar degeneration, Alzheimer’s disease, and controls. NeuroImage. 2010;51(3):970–986. doi:10.1016/j.neuroimage.2010.02.017

48. Looi JC, Rajagopalan P, Walterfang M, et al. Differential putaminal morphology in Huntington’s disease, frontotemporal dementia and Alzheimer’s disease. Aust N Z J Psychiatry. 2012;46(12):1145–1158. doi:10.1177/0004867412457224

49. Cho H, Kim JH, Kim C, et al. Shape Changes of the Basal Ganglia and Thalamus in Alzheimer’s Disease: A Three-Year Longitudinal Study. JAD. 2014;40(2):285–295. doi:10.3233/JAD-132072

50. Tsagkas C, Geiter E, Gaetano L, et al. Longitudinal changes of deep gray matter shape in multiple sclerosis. NeuroImage: Clinical. 2022;35:103137. doi:10.1016/j.nicl.2022.103137

51. Laansma MA, Zhao Y, van Heese EM, et al. A worldwide study of subcortical shape as a marker for clinical staging in Parkinson’s disease. npj Parkinsons Dis. 2024;10(1):223. doi:10.1038/s41531-024-00825-9

52. Nguyen H, Clément M, Mansencal B, Coupé P. Brain structure ages—A new biomarker for multi-disease classification. Human Brain Mapping. 2024;45(1):e26558. doi:10.1002/hbm.26558

53. Marquand AF, Rezek I, Buitelaar J, Beckmann CF. Understanding Heterogeneity in Clinical Cohorts Using Normative Models: Beyond Case-Control Studies. Biological Psychiatry. 2016;80(7):552–561. doi:10.1016/j.biopsych.2015.12.023

54. Pinaya WHL, Scarpazza C, Garcia-Dias R, et al. Using normative modelling to detect disease progression in mild cognitive impairment and Alzheimer’s disease in a cross-sectional multi-cohort study. Sci Rep. 2021;11(1):15746. doi:10.1038/s41598-021-95098-0

55. Verdi S, Kia SM, Yong KXX, et al. Revealing Individual Neuroanatomical Heterogeneity in Alzheimer Disease Using Neuroanatomical Normative Modeling. Neurology. 2023;100(24). doi:10.1212/WNL.0000000000207298

56. Konwar S, Hunyadvari N, Venneri A, Cole JH, Bocchetta M, for the Frontotemporal Lobar Degeneration Neuroimaging Initiative and for the 4-Repeat Tauopathy Neuroimaging Initiative. Neuroanatomical normative modelling in frontotemporal lobar degeneration: higher heterogeneity in the behavioural variant. J Neurol. 2025;272(10):642. doi:10.1007/s00415-025-13378-5

57. Fraza C, Bučková BR, Johansson ME, Helmich RC, Marquand AF, Beckmann CF. Understanding individual neurodegenerative progression in Parkinson’s disease through normative modelling. Sci Rep. 2025;15(1):36659. doi:10.1038/s41598-025-20484-x

58. Korbmacher M, Lie IA, Wesnes K, et al. Normative Modeling of Brain Volume in Multiple Sclerosis Using Healthy Controls. Neurology Open Access. 2026;2(3):e000153. doi:10.1212/WN9.0000000000000153

59. Billot B, Greve DN, Puonti O, et al. SynthSeg: Segmentation of brain MRI scans of any contrast and resolution without retraining. Medical Image Analysis. 2023;86:102789. doi:10.1016/j.media.2023.102789

60. Royston P. Multivariable Model-Building: A Pragmatic Approach to Regression Analysis Based on Fractional Polynomials for Modelling Continuous Variables. John Wiley; 2008.

61. Heinze G, Ambler G, Benner A. mfp: Multivariable Fractional Polynomials. Published online September 19, 2025. Accessed September 22, 2026. https://cran.r-project.org/web/packages/mfp/index.html

62. Young AL, Marinescu RV, Oxtoby NP, et al. Uncovering the heterogeneity and temporal complexity of neurodegenerative diseases with Subtype and Stage Inference. Nat Commun. 2018;9(1):4273. doi:10.1038/s41467-018-05892-0

63. Van Griethuysen JJM, Fedorov A, Parmar C, et al. Computational Radiomics System to Decode the Radiographic Phenotype. Cancer Research. 2017;77(21):e104–e107. doi:10.1158/0008-5472.CAN-17-0339

64. Eisen MB, Spellman PT, Brown PO, Botstein D. Cluster analysis and display of genome-wide expression patterns. Proc Natl Acad Sci USA. 1998;95(25):14863–14868. doi:10.1073/pnas.95.25.14863

65. Weintraub S, Wicklund AH, Salmon DP. The Neuropsychological Profile of Alzheimer Disease. Cold Spring Harbor Perspectives in Medicine. 2012;2(4):a006171–a006171. doi:10.1101/cshperspect.a006171

66. Neary D, Snowden J, Mann D. Frontotemporal dementia. The Lancet Neurology. 2005;4(11):771-780. doi:10.1016/S1474-4422(05)70223-4

67. Kehagia AA, Barker RA, Robbins TW. Neuropsychological and clinical heterogeneity of cognitive impairment and dementia in patients with Parkinson’s disease. The Lancet Neurology. 2010;9(12):1200–1213. doi:10.1016/S1474-4422(10)70212-X

68. Benedict RHB, DeLuca J, Enzinger C, Geurts JJG, Krupp LB, Rao SM. Neuropsychology of Multiple Sclerosis: Looking Back and Moving Forward. J Int Neuropsychol Soc. 2017;23(9-10):832–842. doi:10.1017/S1355617717000959

69. Rao YL, Ganaraja B, Murlimanju BV, Joy T, Krishnamurthy A, Agrawal A. Hippocampus and its involvement in Alzheimer’s disease: a review. 3 Biotech. 2022;12(2):55. doi:10.1007/s13205-022-03123-4

70. Poulin SP, Dautoff R, Morris JC, Barrett LF, Dickerson BC. Amygdala atrophy is prominent in early Alzheimer’s disease and relates to symptom severity. Psychiatry Research: Neuroimaging. 2011;194(1):7–13. doi:10.1016/j.pscychresns.2011.06.014

71. Klein JC, Rushworth MFS, Behrens TEJ, et al. Topography of connections between human prefrontal cortex and mediodorsal thalamus studied with diffusion tractography. NeuroImage. 2010;51(2):555–564. doi:10.1016/j.neuroimage.2010.02.062

72. Girn M, Setton R, Turner GR, Spreng RN. The “limbic network,” comprising orbitofrontal and anterior temporal cortex, is part of an extended default network: Evidence from multi-echo fMRI. Network Neuroscience. 2024;8(3):860–882. doi:10.1162/netn_a_00385

73. Cifelli A, Arridge M, Jezzard P, Esiri MM, Palace J, Matthews PM. Thalamic neurodegeneration in multiple sclerosis. Annals of Neurology. 2002;52(5):650–653. doi:10.1002/ana.10326

74. Eshaghi A, Marinescu RV, Young AL, et al. Progression of regional grey matter atrophy in multiple sclerosis. Brain. 2018;141(6):1665–1677. doi:10.1093/brain/awy088

75. Trufanov A, Bisaga G, Skulyabin D, et al. Thalamic nuclei degeneration in multiple sclerosis. Journal of Clinical Neuroscience. 2021;89:375–380. doi:10.1016/j.jocn.2021.05.043

76. Chen Y, Zhu G, Liu D, et al. The morphology of thalamic subnuclei in Parkinson’s disease and the effects of machine learning on disease diagnosis and clinical evaluation. Journal of the Neurological Sciences. 2020;411:116721. doi:10.1016/j.jns.2020.116721

77. Geevarghese R, Lumsden DE, Hulse N, Samuel M, Ashkan K. Subcortical Structure Volumes and Correlation to Clinical Variables in Parkinson’s Disease. Journal of Neuroimaging. 2015;25(2):275–280. doi:10.1111/jon.12095

78. Guo CC, Sturm VE, Zhou J, et al. Dominant hemisphere lateralization of cortical parasympathetic control as revealed by frontotemporal dementia. Proc Natl Acad Sci USA. 2016;113(17). doi:10.1073/pnas.1509184113

79. Kowiański P, Dziewiątkowski J, Kowiańska J, Moryś J. Comparative Anatomy of the Claustrum in Selected Species: A Morphometric Analysis. Brain Behav Evol. 1999;53(1):44–54. doi:10.1159/000006581

80. Baizer JS, Sherwood CC, Noonan M, Hof PR. Comparative organization of the claustrum: what does structure tell us about function? Front Syst Neurosci. 2014;8. doi:10.3389/fnsys.2014.00117

81. the Alzheimer’s Disease Neuroimaging Initiative, Bernstein AS, Rapcsak SZ, Hornberger M, Saranathan M. Structural Changes in Thalamic Nuclei Across Prodromal and Clinical Alzheimer’s Disease. JAD. 2021;82(1):361–371. doi:10.3233/JAD-201583

82. Ryan NS, Keihaninejad S, Shakespeare TJ, et al. Magnetic resonance imaging evidence for presymptomatic change in thalamus and caudate in familial Alzheimer’s disease. Brain. 2013;136(5):1399–1414. doi:10.1093/brain/awt065

83. Low A, Mak E, Malpetti M, et al. Asymmetrical atrophy of thalamic subnuclei in Alzheimer’s disease and amyloid-positive mild cognitive impairment is associated with key clinical features. Alz & Dem Diag Ass & Dis Mo. 2019;11(1):690–699. doi:10.1016/j.dadm.2019.08.001

84. Hodges JR, Patterson K, Ward R, et al. The differentiation of semantic dementia and frontal lobe dementia (temporal and frontal variants of frontotemporal dementia) from early Alzheimer’s disease: A comparative neuropsychological study. Neuropsychology. 1999;13(1):31–40. doi:10.1037/0894-4105.13.1.31

85. Weintraub D, Simuni T, Caspell-Garcia C, et al. Cognitive performance and neuropsychiatric symptoms in early, untreated Parkinson’s disease. Movement Disorders. 2015;30(7):919–927. doi:10.1002/mds.26170

