## Supplementary Figures for "Deep grey matter atrophy across neurodegenerative disorders: a normative modelling study"

**Supplementary Figure 1.** Age and sex distribution of the study cohorts.

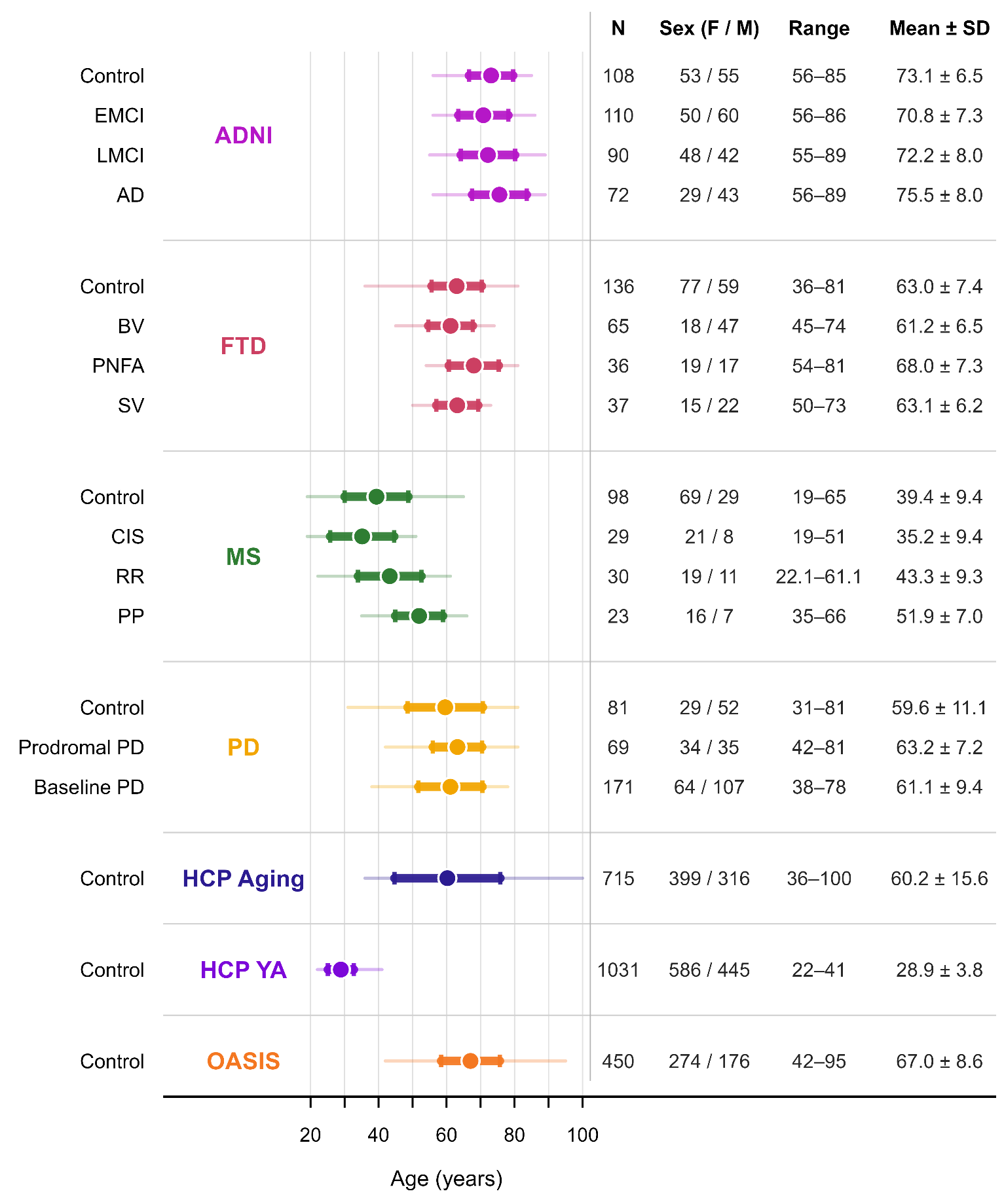

**Supplementary Figure 2.** Sex specific normative age-related volume charts for all deep grey matter structures in healthy controls, males and females, left and right hemispheres.

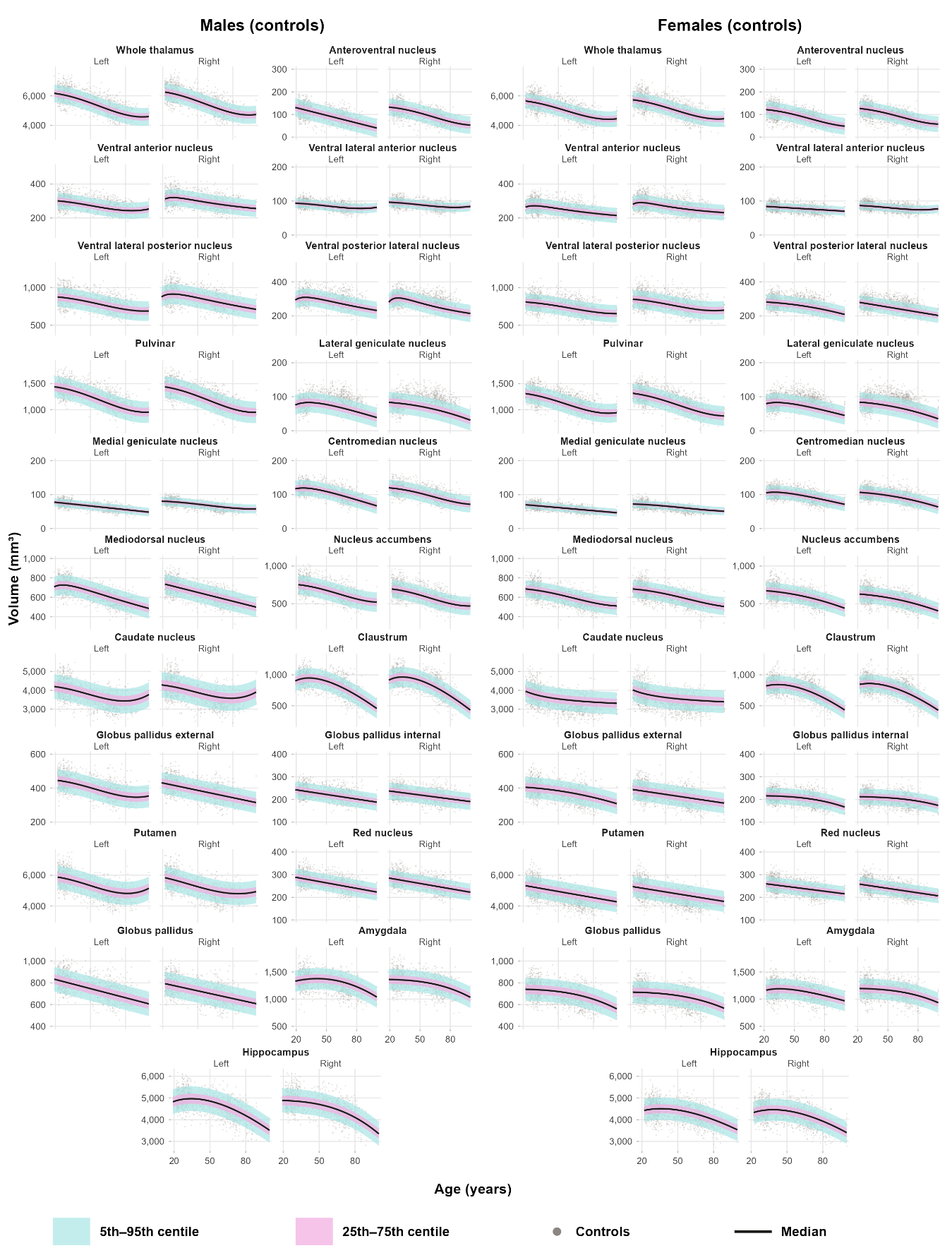

**Supplementary Figure 3.** Normative model deep grey matter volume Δz maps for all disease subtypes

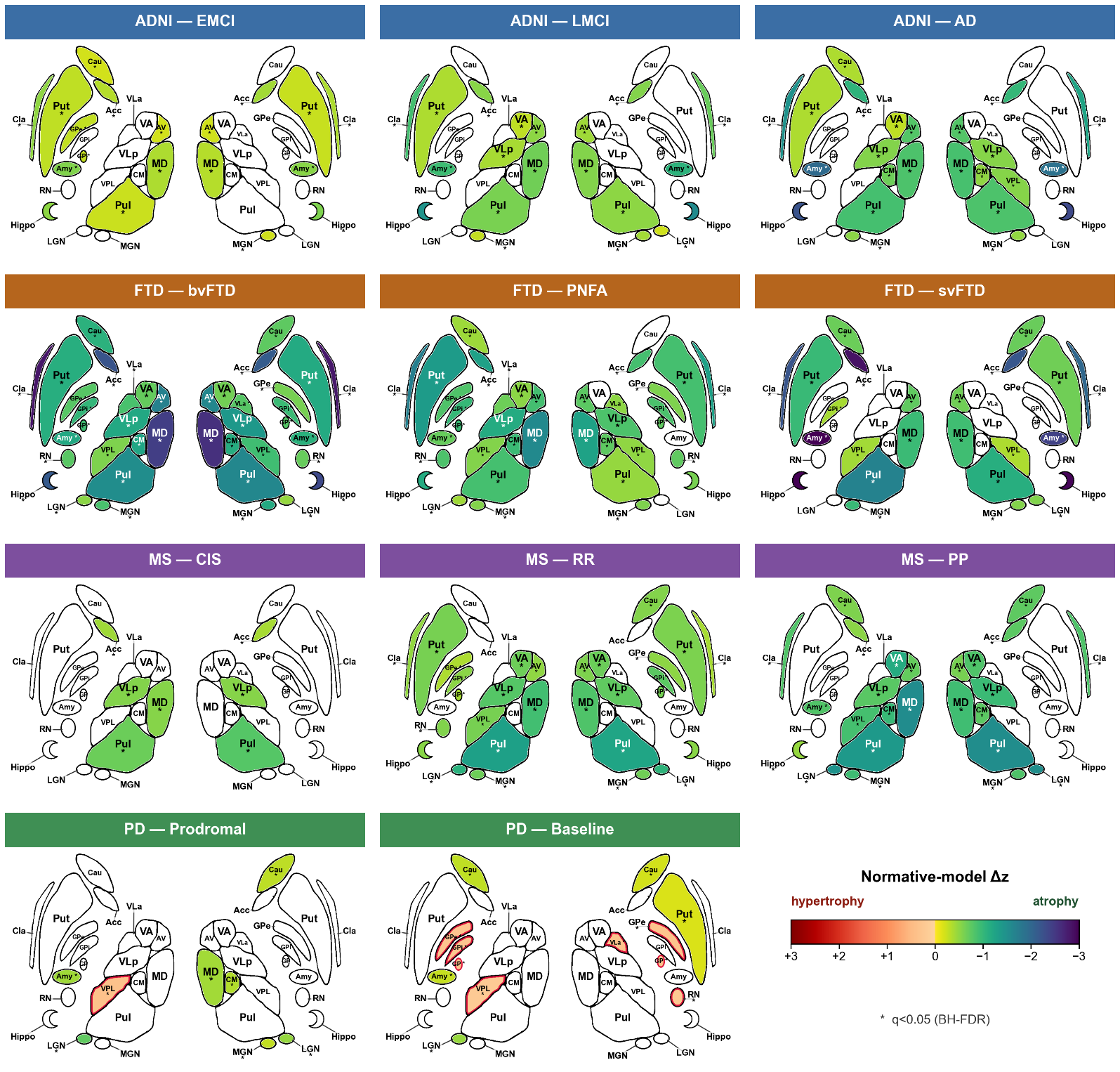

**Supplementary Figure 4.** Laterality of deep gray matter nuclei where the colored side are the relatively smaller hemisphere

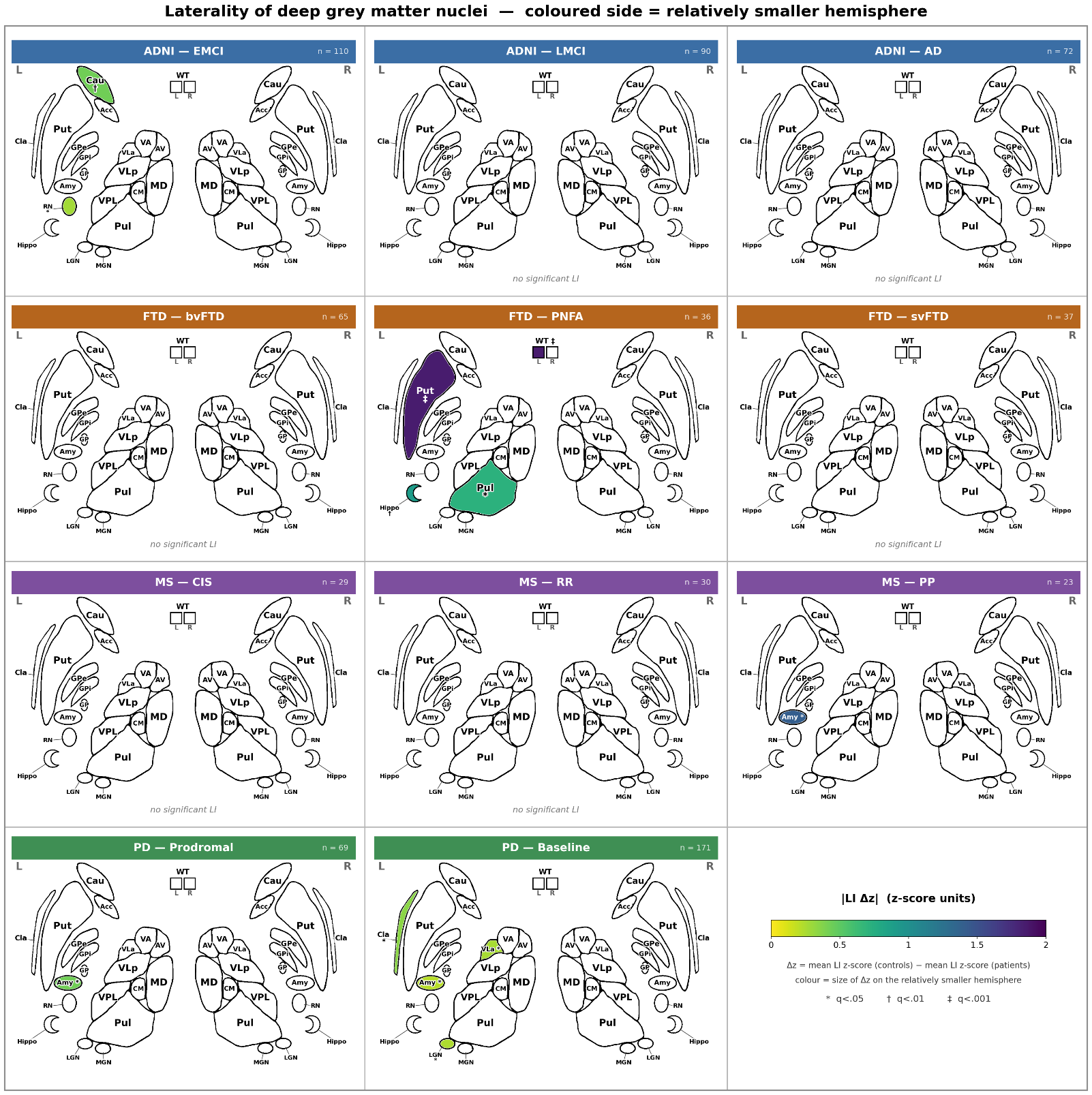

**Supplementary Figure 5.** Right-hemisphere deep gray matter volume deviations across different neurodegenerative diseases (left Δz network values also shown)

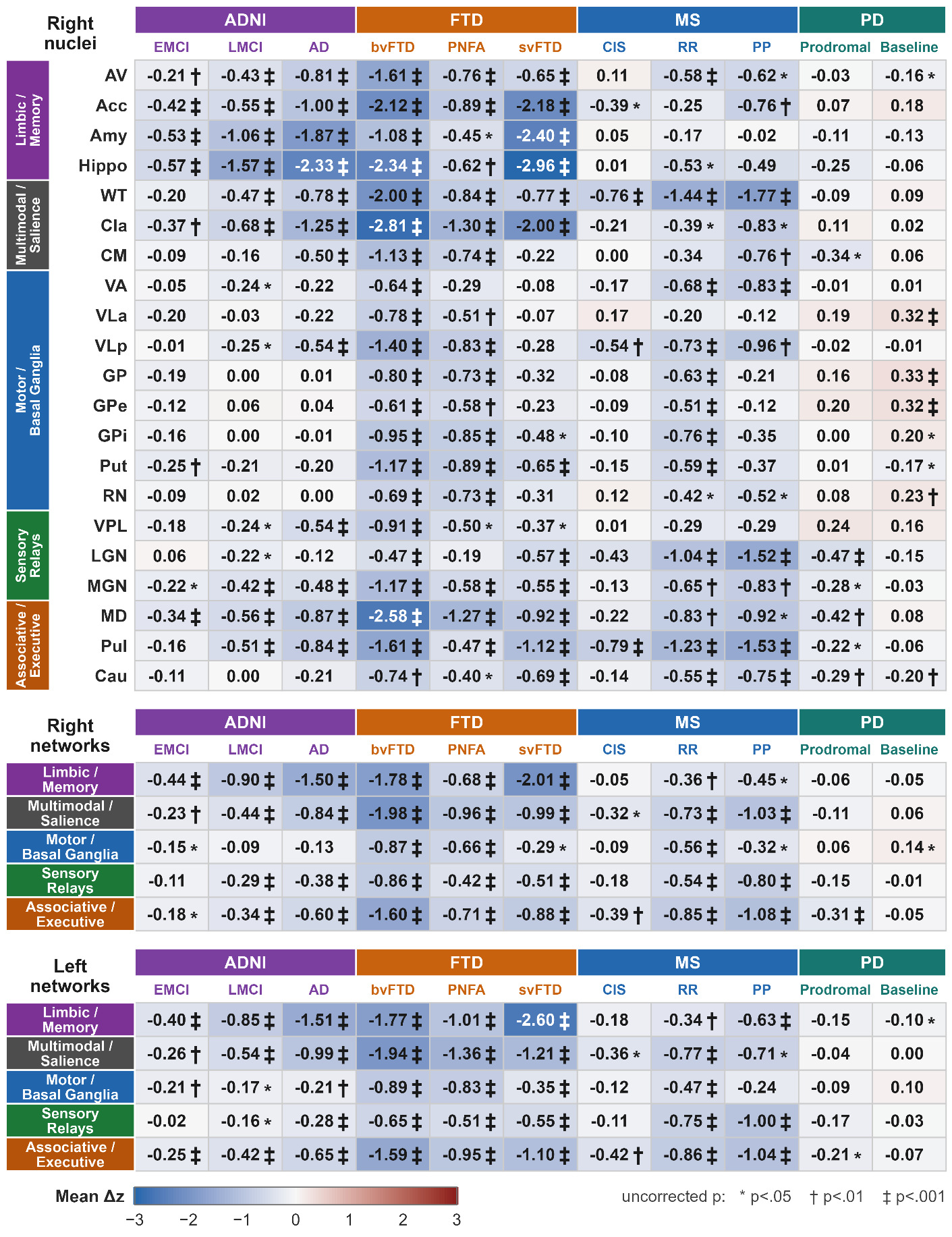

**Supplementary Figure 6.** Radar plots for all disease subtypes displaying regional Δz values organised by functional system for the left hemisphere.

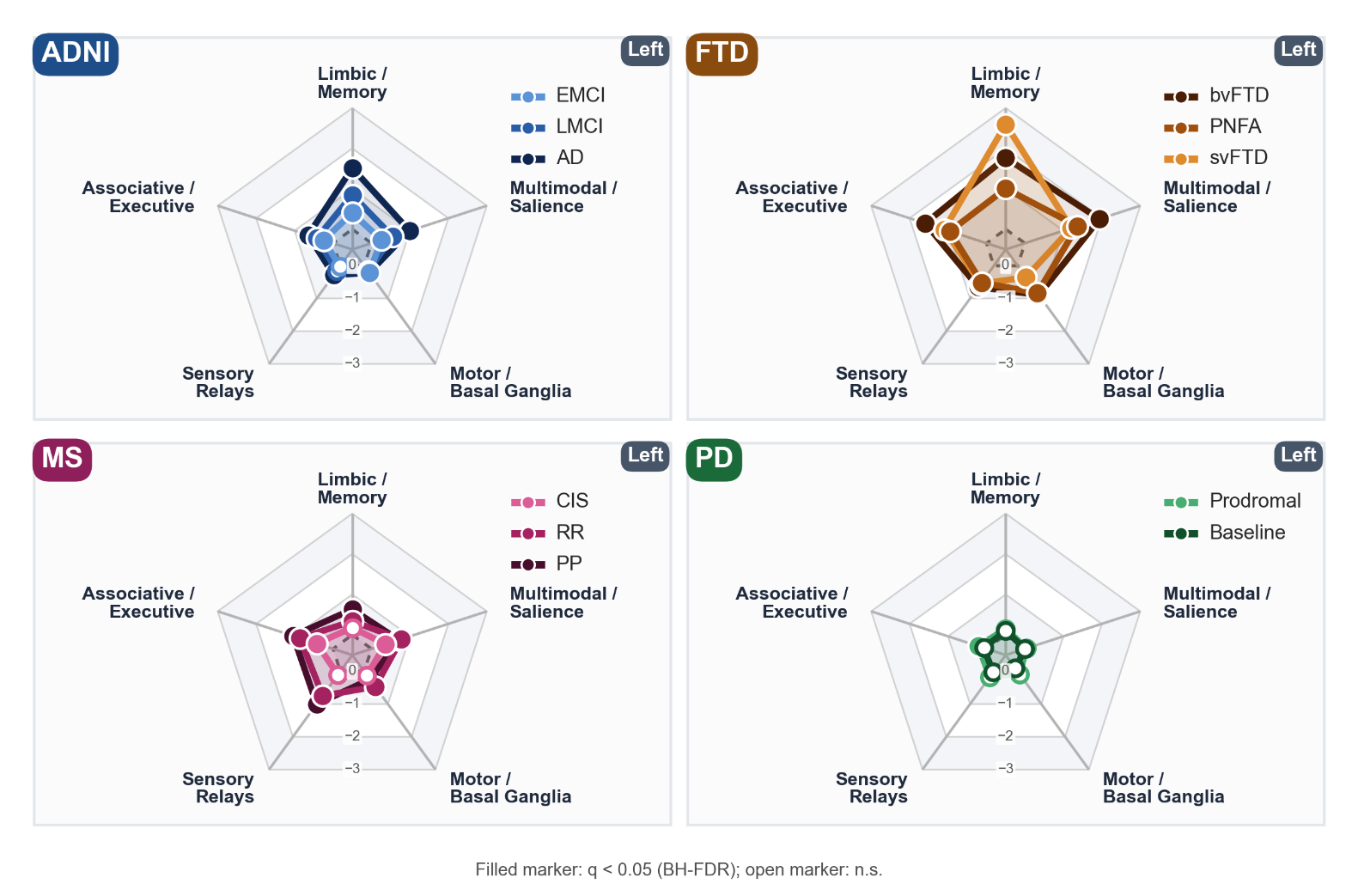

**Supplementary Figure 7.** Nucleus-level normative model Δz in ADNI (MCI and AD) and NACC (MCI and AD), showing atrophy in the nuclei that survive FDR correction (q < 0.05).

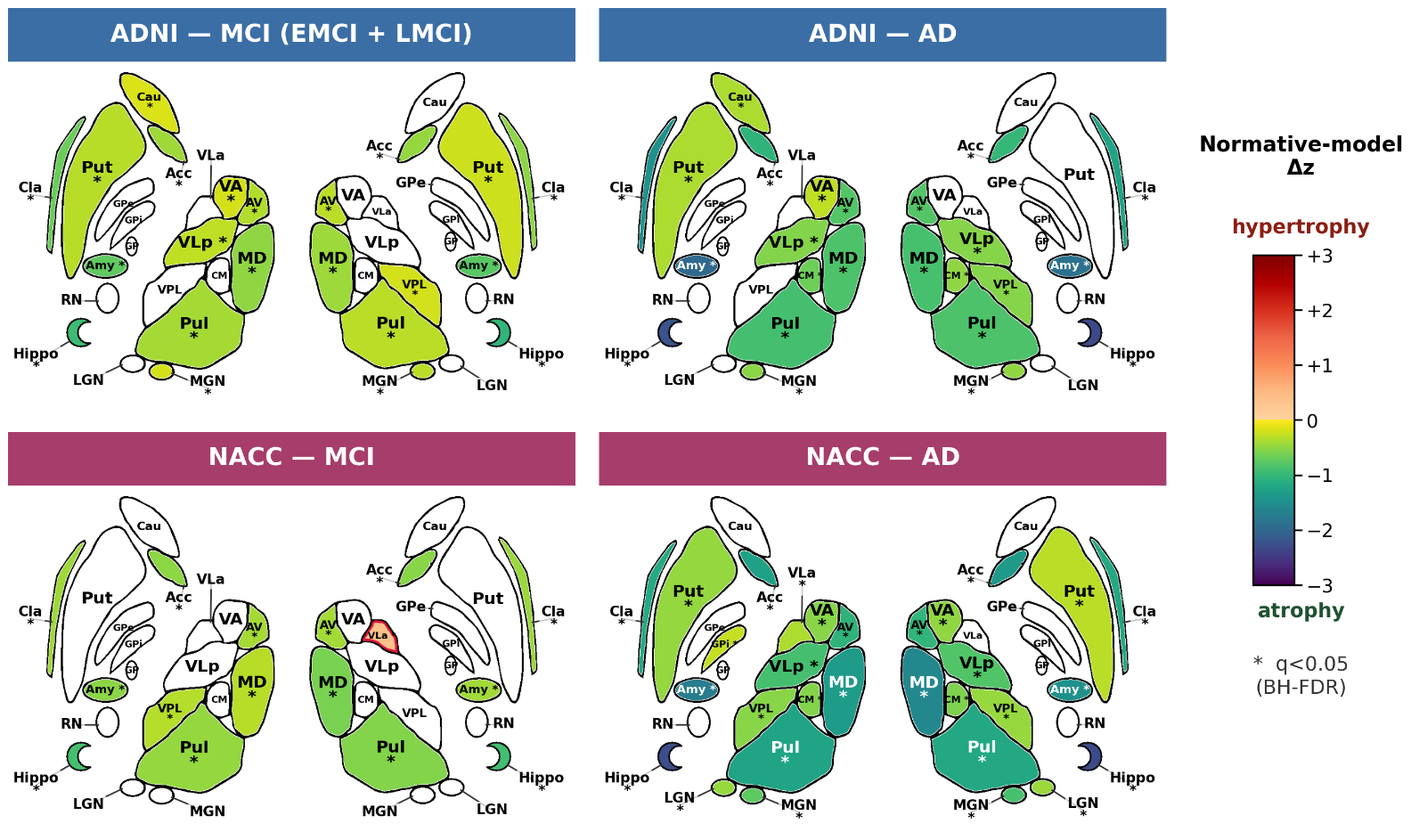

**Supplementary Figure 8.** Stability of divergence ages across left-hemisphere nuclear volumes in Alzheimer’s disease arranged by functional group.

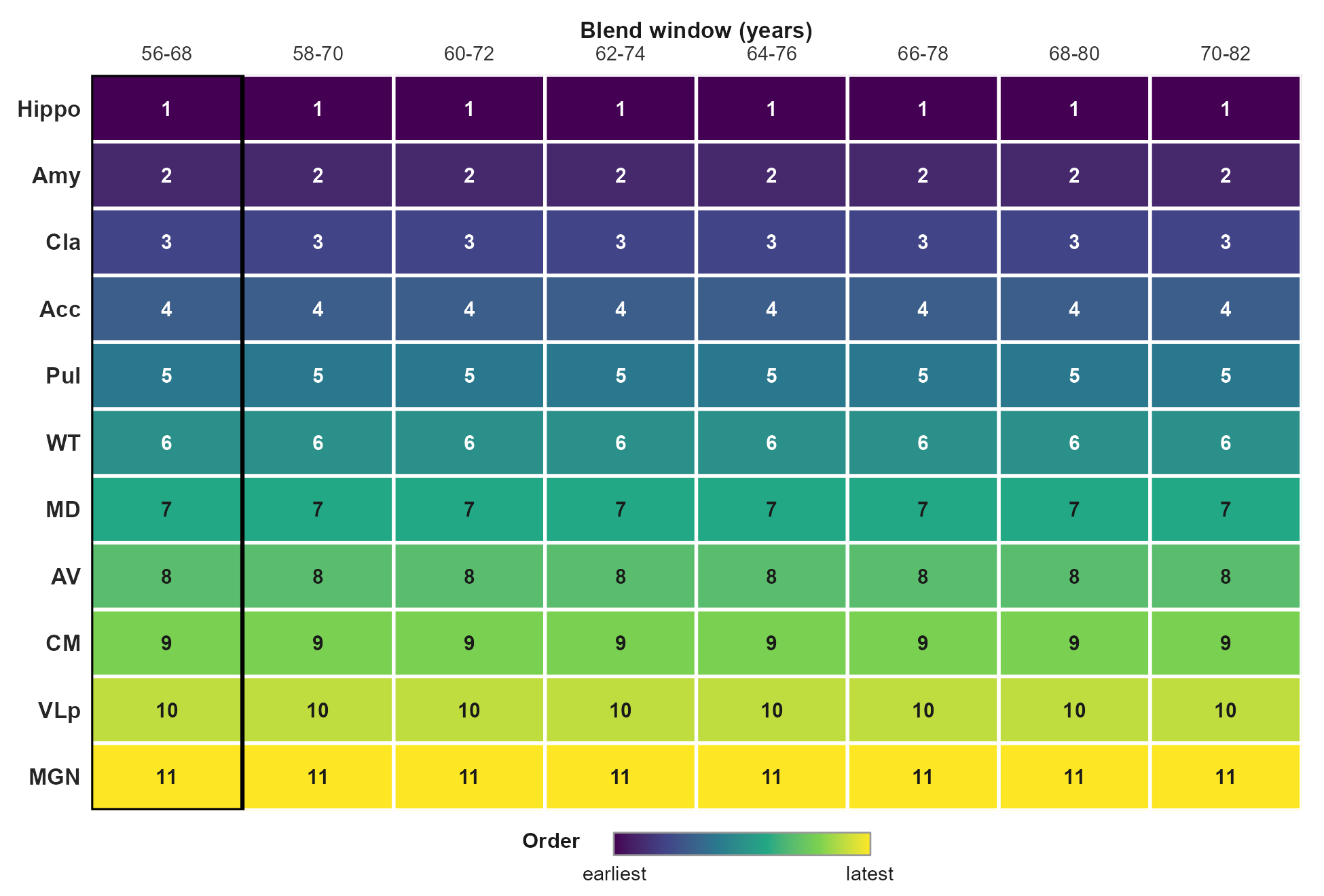

**Supplementary Figure 9.** Volume and shape differences (Δz) across deep grey matter nuclei in semantic variant FTD (svFTD) compared with controls; red outlines mark shape measures whose change exceeds that of volume.

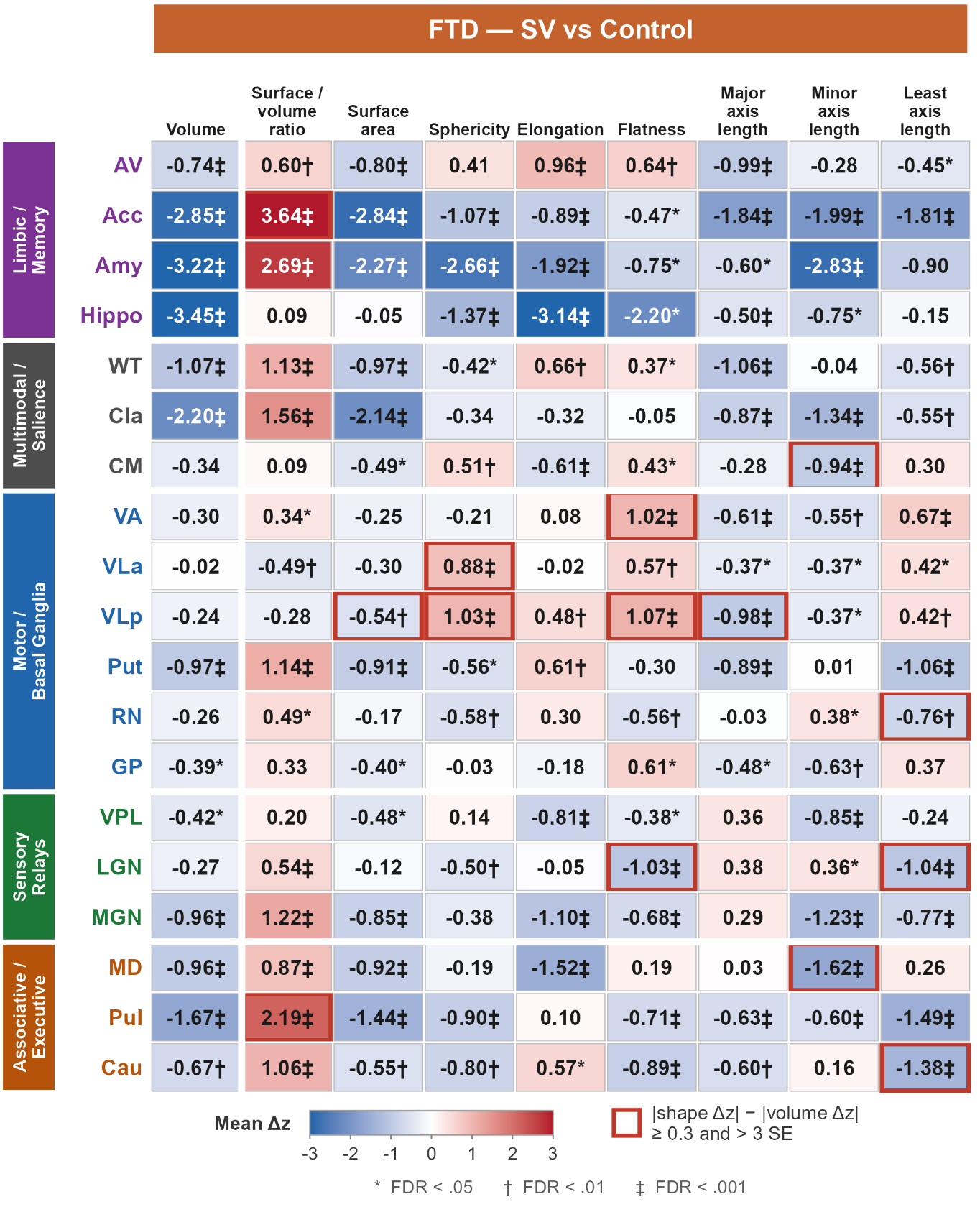

**Supplementary Figure 10.** Shape - volume redundancy across deep grey matter (arranged according to functional networks)

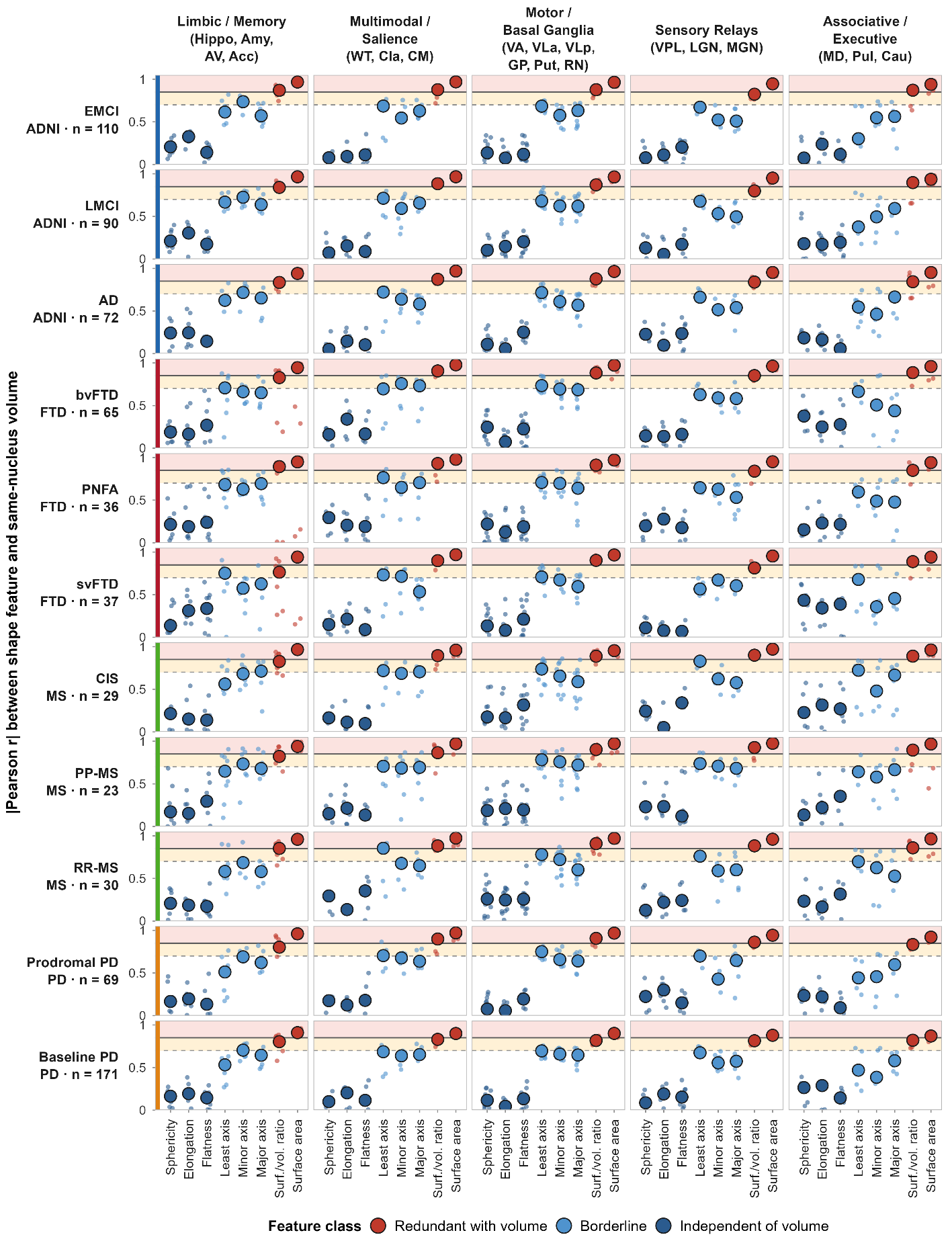

**Supplementary Figure 11.** Does shape divergence lead volume divergence? Onset ages of shape and volume shown in representative in AD, bvFTD, prodromal PD and primary progressive MS.

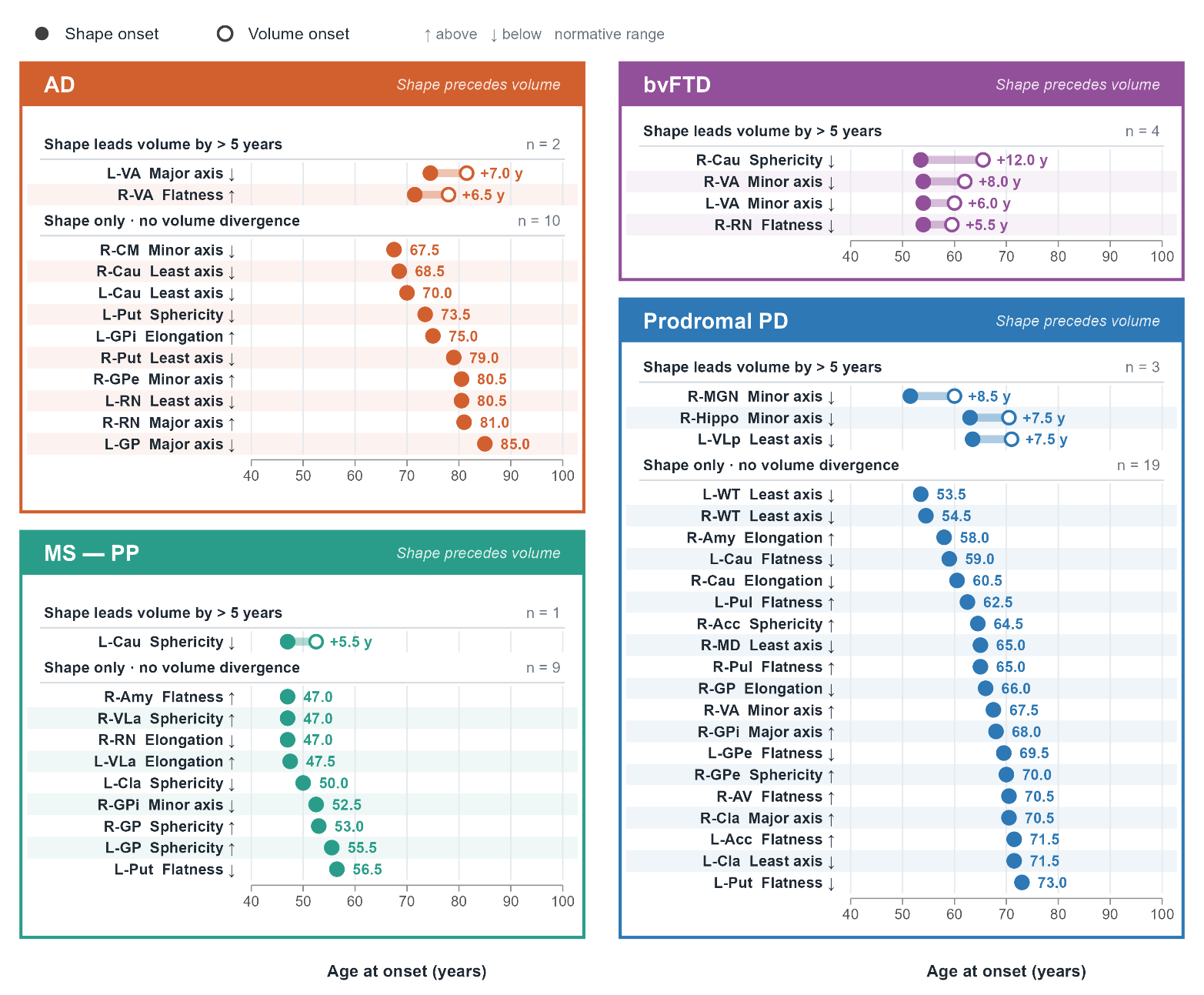

**Supplementary Figure 12.** PC1 and PC2 scores of each disease subtype relative to controls, for left and right deep grey matter nuclei.

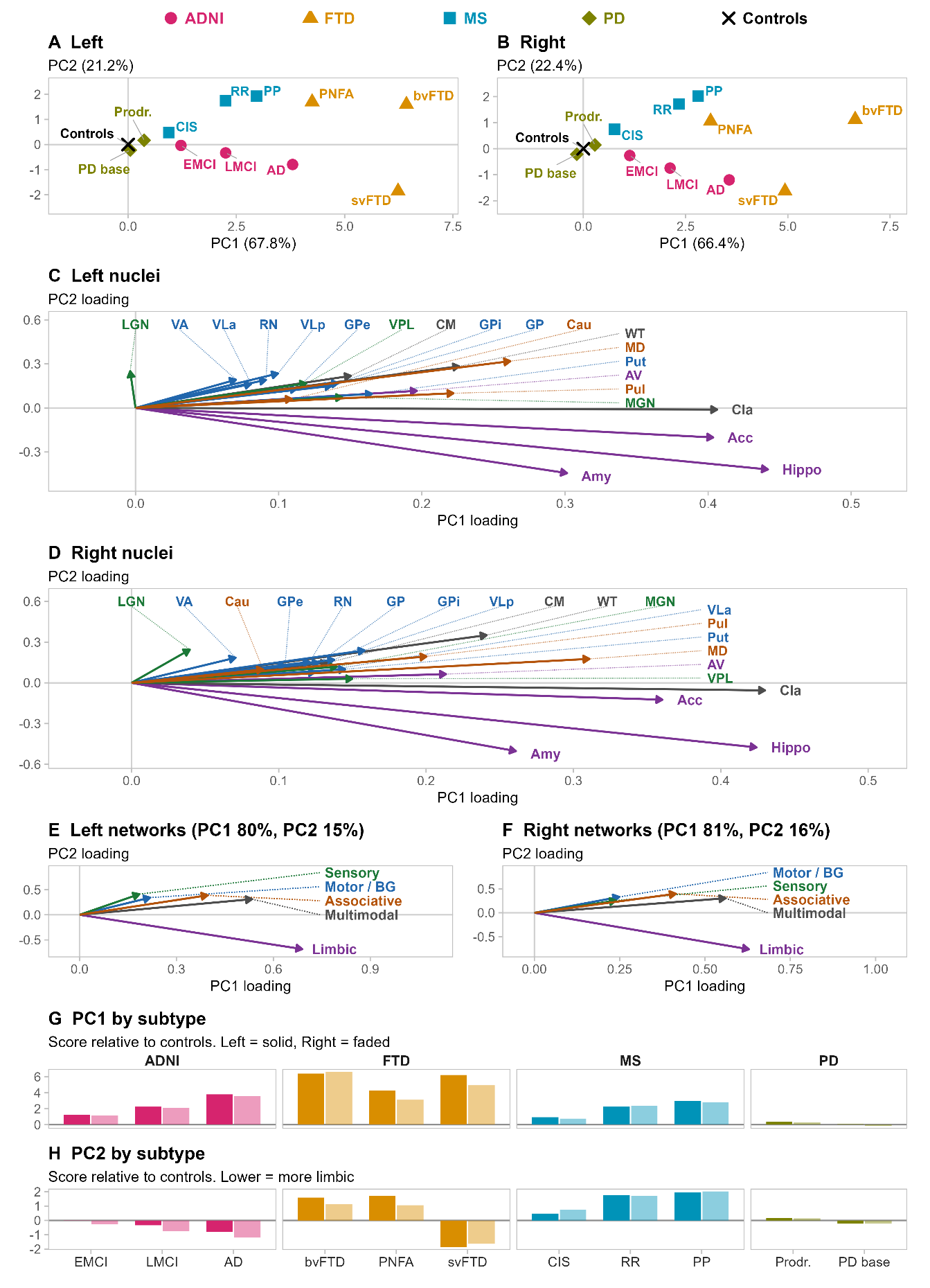

**Supplementary Figure 13.** Associations between bilateral deep grey matter volume z-scores and neuropsychological performance in each stage and subtype of Alzheimer’s disease, frontotemporal dementia, Parkinson’s disease and multiple sclerosis, with each group analysed separately.

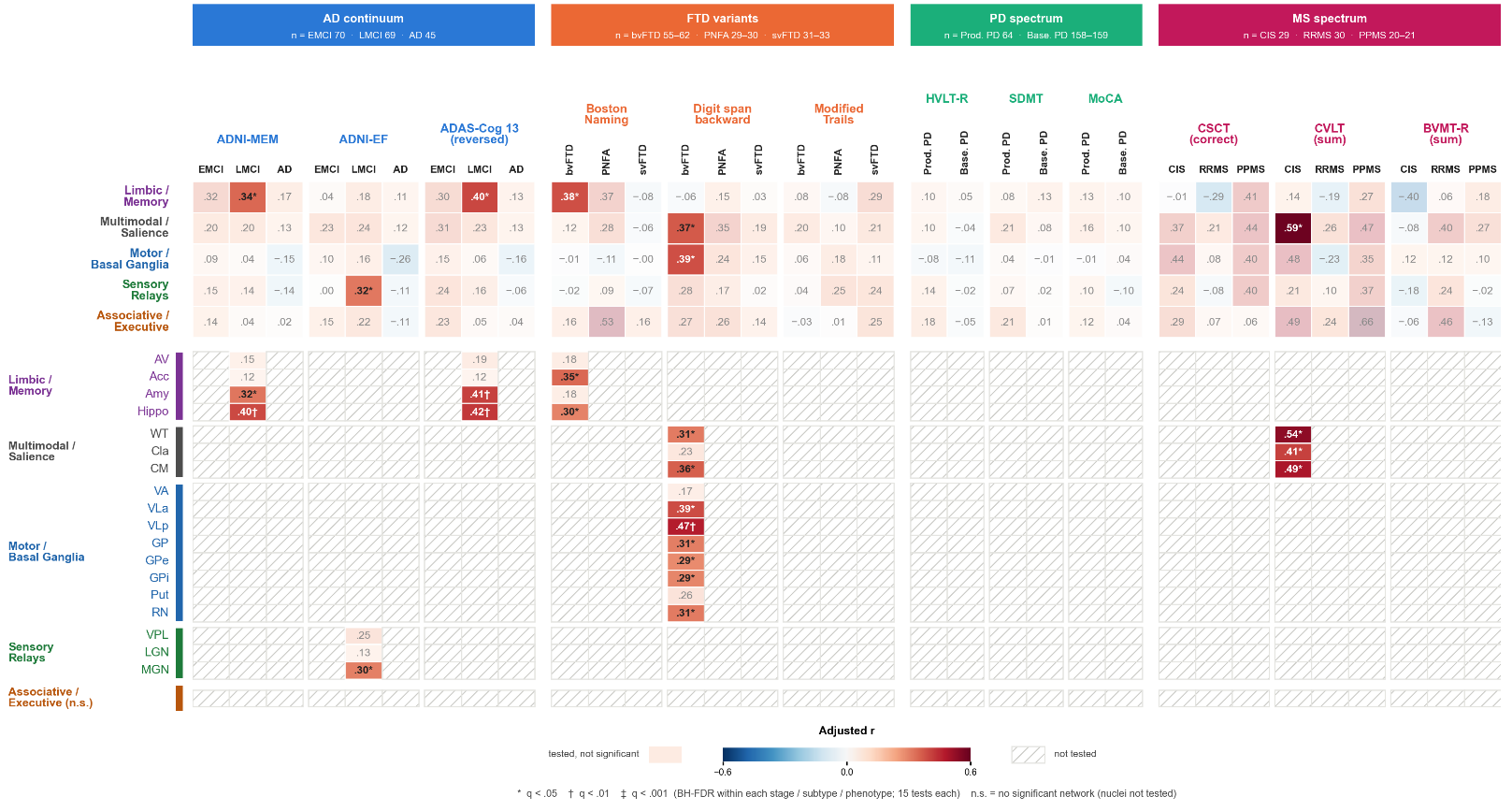
